# HMGB2 stabilizes RNA-DNA triplexes and facilitates triplex-dependent gene expression control

**DOI:** 10.64898/2026.12.10.772813

**Authors:** Marie E. Bayer, Maximilian Braun, Julia Stötzel, Timothy Warwick, Agnes Y. Krüger, Stefan Günther, Kirsten Schaubruch, James A. Oo, Alina Brandl, Praveenya Tirunagari, Konstantin Mineev, Luise-Elektra Keller, Gabrijela Dumbović, Alfredo Cabrera-Orefice, Gernot Längst, Holger Bierhoff, Julia Wirmer-Bartoschek, Ralf Heermann, Ilka Wittig, Matthias S. Leisegang, Harald Schwalbe, Ralf P. Brandes

## Abstract

RNA-DNA triplexes impact gene expression despite low melting temperatures *ex vivo*. We hypothesize that in cellular systems, proteins might facilitate triplex-dependent gene expression. By proteomic screening, genomic co-localization and affinity purification, numerous potential triplex-interacting proteins were identified in human endothelial cells. As a particularly strong interacting candidate, subsequent analyses focused on the high mobility group box 2 (HMGB2) protein. HMGB2 associated with the well-studied *MEG3*-*TGFBR1* triplex. Biochemical (EMSA, MST, proximity ligation assays) and biophysical assays (CD and thermal melting) support direct binding. Importantly, HMGB2 increases the melting temperature of the *MEG3*-*TGFBR1* RNA-DNA triplex from 43 to 47 °C, suggesting a triplex stabilizing function. Importantly, depletion of HMGB2 had the same effect on target gene expression as depletion of the triplex forming RNA *MEG3*: It increased the expression of *TGFBR1* and *TGFB2* in human endothelial cells. Deletion of the HMG-box 2 domain of HMGB2 not only impaired triplex association but also blocked the effect on the expression of the triplex target genes. These findings identify HMGB2 as a triplex-stabilizing architectural factor pointing at a general function of proteins to affect triplex biology *in vivo*.

## Introduction

DNA and RNA form diverse higher-order structures that extend beyond their canonical genetic roles^1,2^. Long non-coding RNAs (lncRNAs) contribute to gene regulation through interactions with chromatin and chromatin-associated proteins^3^. A pivotal mechanism involves the formation of RNA-DNA hybrid structures occurring in the form of R-loops and RNA-DNA triplexes^4^. Among these, triplex formation represents an emerging epigenetic mechanism by which lncRNAs can regulate gene expression, in part by a sequence-specific manner^1,5^.

RNA-DNA triplexes form when a single-stranded RNA binds the major groove of double-stranded DNA through Hoogsteen or reverse Hoogsteen hydrogen bonding, often targeting purine-rich DNA tracts^6–8^. The stability of RNA-DNA triplexes depends on their length, composition, and RNA modification state^9,10^. In contrast to R-loops, RNA-DNA triplexes are resistant to RNase H cleavage, which helps distinguish these structures from RNA-DNA hybrids^11–13^. Computational predictions and genome-wide biochemical mapping suggest triplex formation to be widespread and physiologically relevant^14–17^. However, direct characterization of triplex biology in living cells remains challenging. In fact, only a limited number of lncRNAs, such as *HIF1α-AS1*^18^, *HOTAIR*^19,20^, *FENDRR*^17,20,21^, *MEG3*^17,20,22^, and *KHPS1*^23,24^, have been proposed to form physiologically relevant triplexes *in vivo*. Triplex-forming RNAs have been linked to recruitment or modulation of chromatin environment, its regulators and transcription factors such as the N-terminal region of histone H3^25^, PRC2^21,22^, SET1A^26^, E2F1^23,24^, p300^23,24^, or MPP8^18^. The interaction with these proteins probably does not occur at the triplex-forming region of the RNA, as exemplified for *MEG3* and PRC2 binding^22^.

A substantial conceptual problem of triplex biology is the fact that even in *ex vivo* studies, triplexes are thermally not very stable. The stability of RNA-DNA triplexes depends on sequence, strand composition and solution conditions, and dissociation of the RNA third strand precedes melting of the DNA duplex.^8–10,17^ Whether architectural proteins stabilize these assemblies in chromatin remains incompletely understood. Considering molecular crowding and the complex architecture of the nucleus in which countless interactions occur simultaneously, it is hard to imagine that such weak interactions are sufficient to direct RNAs together with the above-mentioned proteins to certain small triplex forming sites in the genome to significantly impact gene expression. On this basis, we hypothesize that proteins facilitate this process by stabilizing triplexes, for example through a scaffolding function. Here, we combined several orthogonal screens for triplex-interacting proteins and identified a number of significant interactors, among them HMG-box-containing proteins. We characterized the binding and stabilizing activity of High mobility group box 2 (HMGB2) protein toward the *MEG3*-*TGFBR1* RNA-DNA triplex and investigated its contribution to triplex-linked transcriptional regulation in endothelial cells.

## Results

### Several protein domains are associated with RNA-DNA triplexes

As there is currently no specific method to identify triplex-binding proteins, we performed three orthogonal approaches to enrich for potential binders. The first one relies on RNase H treatment. Unlike the RNAs in R-loops, RNAs in triplexes are RNase H resistant^11,22^. To systematically identify potential RNA-DNA triplex-associated proteins, we determined the effects of RNase H digestion on the DNA-associated proteome. Anti-dsDNA immunoprecipitation from HUVEC nuclear extracts was followed by on-bead RNase H treatment and LC-MS/MS analysis (**Fig. 1a**). Comparison with non-RNase H-treated dsDNA-immunoprecipitates revealed several hundred proteins as either enriched or depleted in recovery after RNase H digestion (**Fig. 1b, Sup. Table 1**), with distinct abundance patterns among the top-ranked differential proteins (**Fig. 1c, Sup. Table 2**). InterPro analysis revealed that a number of domains, such as double-stranded RNA-binding, K homology domains, RNA recognition motif domains and high mobility group boxes, were more prevalent in the RNase H-treated group compared with the controls (**Fig. 1d, Sup. Table 3).** A STRING network construction followed by clustering and gene set enrichment analysis placed these proteins within functional groups related to chromatin organization, RNA processing and ribosome biogenesis (**Fig. 1e**).

**Figure 1.**
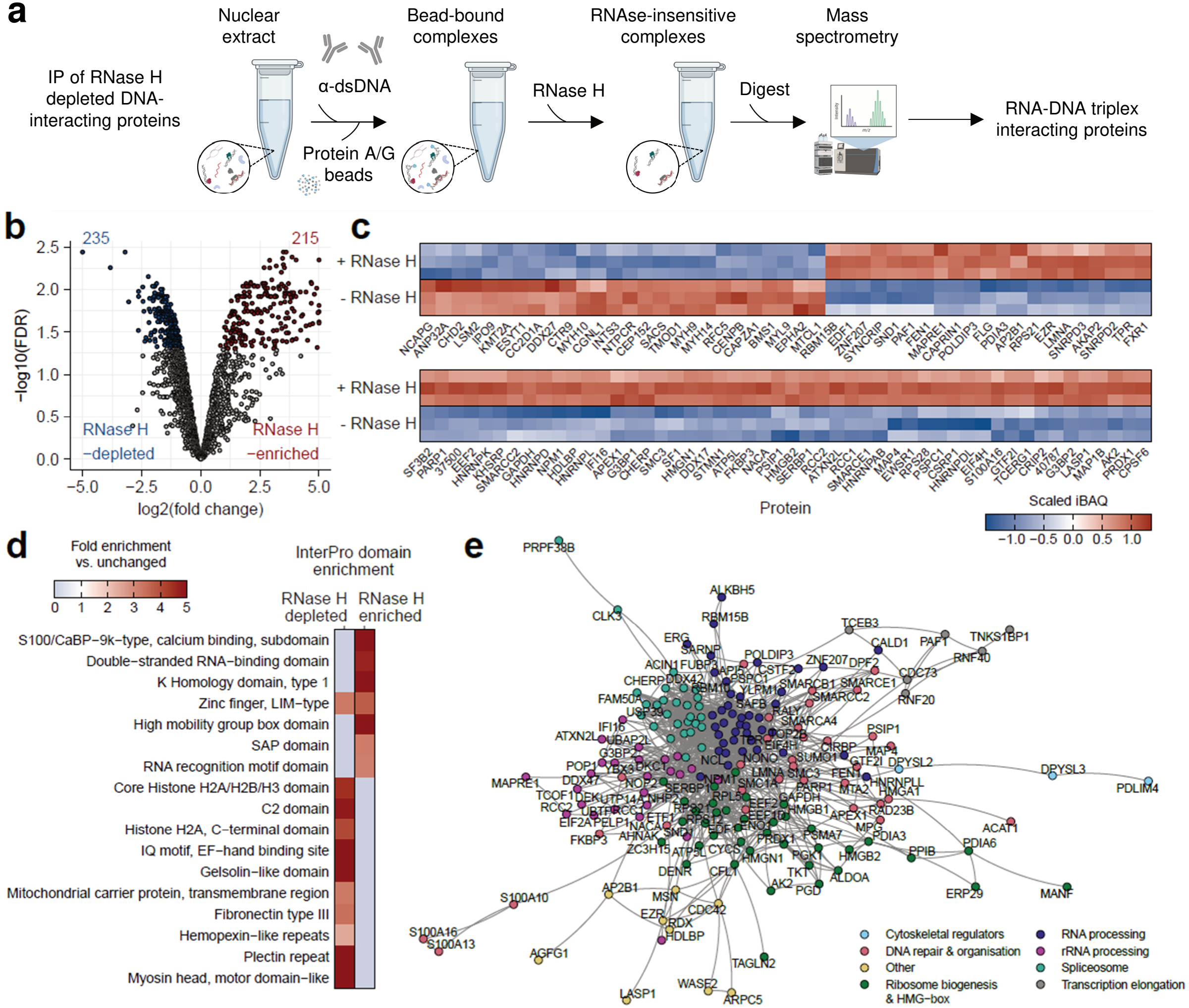
Anti-dsDNA pulldown with RNase H treatment identifies putative RNA-DNA triplex-associated proteins. **(a)** Schematic of anti-dsDNA +/- RNase H immunoprecipitation and mass spectrometry experiment. **(b)** Differential analysis of protein abundance in RNase H-treated vs untreated anti-dsDNA immunoprecipitation. **(c)** Top-ranked differentially abundant proteins as Z-score scaled iBAQ values. **(d)** InterPro PFAM domain enrichment analysis of differential proteins vs. proteins unchanged in abundance following RNase H treatment. **(e)** STRINGdb network of RNase H-enriched proteins, subjected to Louvain clustering and functionally annotated by terms derived from gene set enrichment analysis of resulting clusters.

The second approach is based on the computational intersection of triplex target regions in the DNA with ChIP-seq data to identify proteins enriched in triplex regions of the genome. Genomic RNA-DNA triplex target sites (TTS) retrieved from the TripLexicon^14^ database, empirical all-to-all RNA-DNA interaction data generated by Red-C^27,28^, and protein-DNA interactions derived from publicly available ChIP-sequencing experiments available via the ChIP-Atlas ^29^ database were combined and used as input (**Fig. 2a**). Putative triplex target sites in HUVEC and K-562 cells, selected for their well-characterized epigenomic profile, were identified by intersecting the empirical RNA-DNA interaction data with the predicted RNA-DNA triplexes and selecting regions where the same RNA was both predicted and measured to be interacting. This enabled the assessment of individual protein binding at either triplex or non-triplex regions. In a subsequent step, these were further analyzed for relative enrichment in a permutation-based approach, where regions were recursively sampled and protein binding extent compared in either a region- or peak-based manner. Each of these approaches identified proteins enriched in genomic co-localization at predicted triplex target sites, including a number of the candidates identified in the aforementioned dsDNA-IP-MS experiment (**Fig. 2b&c, Sup. Tables 4&5**). Importantly, this increased specificity, as several proteins identified in the first screen were not enriched, including SRSF9, EWSR1, PARP1, and LMNA (**Fig. 2d&e, Sup. Tables 6&7**). The genomic co-localization approach also enabled the analysis of predicted triplexes formed by individual RNAs. For several nuclear-localized and chromatin-associated lncRNAs (*KCNQ1OT1*^30^, *XACT*^31^, *LINC-PINT*^32^, *NEAT1*^33,34^, *MEG3*^22^ and *MALAT1*^34^), more than 75% of the putative triplex target sites co-localized with at least one protein positively enriched in the dsDNA-IP-MS and significantly enriched in overall triplex co-localization (**Fig. 2f**). In further analysis of a putative *MEG3* triplex target site at the promoter region of *ANKLE2*, ChIP-seq peaks could be observed for several candidate genes: *ERG*, *HMGB1*, *HMGB2*, *HNRNPL*, *NONO*, *SMARCA4* and *UBTF* (**Fig. 2g**).

**Figure 2.**
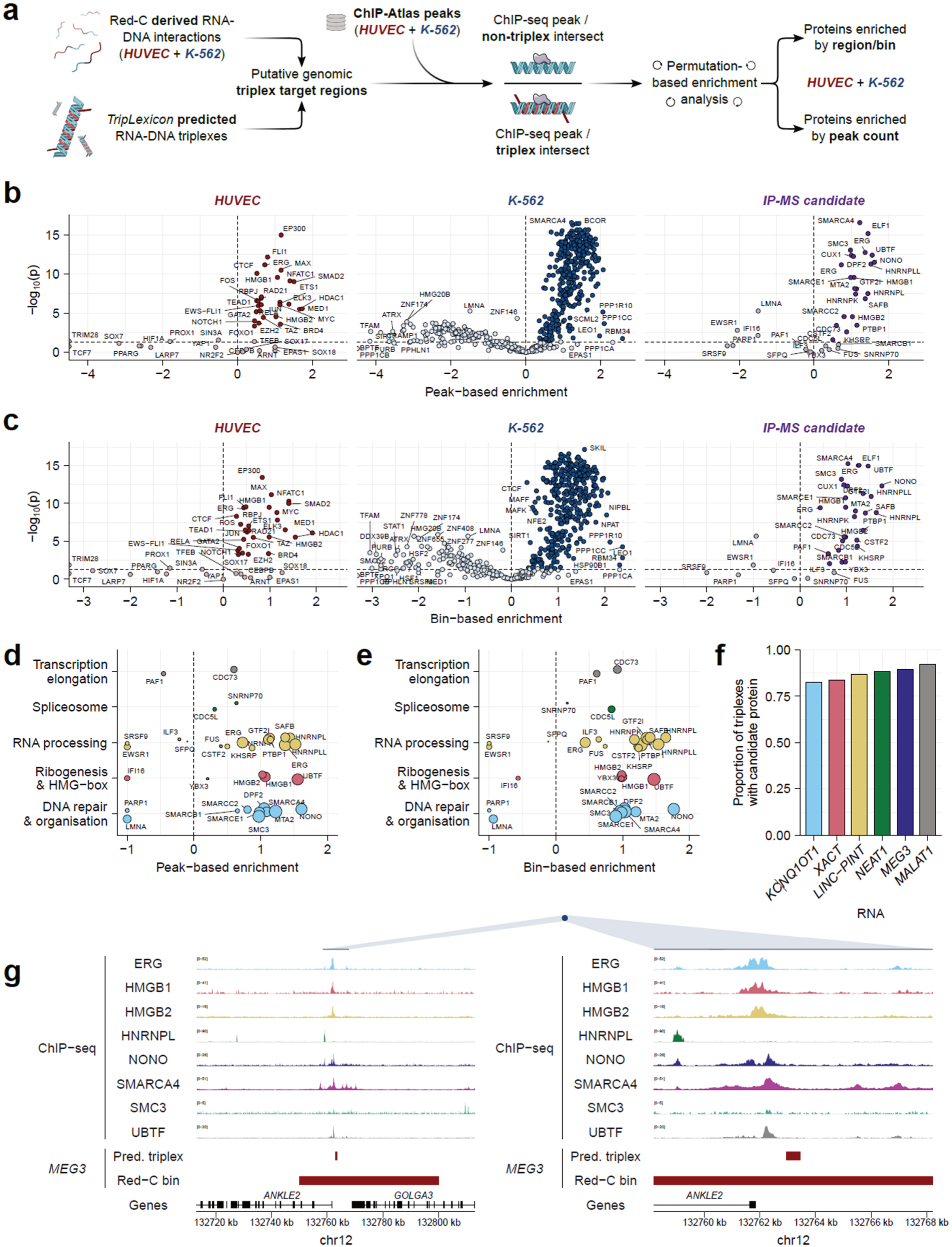
Genomic co-localization of proteins with putative RNA-DNA triplexes. **(a)** Schematic of the genomic co-localisation analysis. Putative triplex target regions, defined from Red-C RNA-DNA interactions and TripLexicon predictions, were intersected with ChIP-Atlas peaks (HUVEC and K-562) and tested for enrichment by permutation in either bin-based or peak-based analyses. **(b-c)** Peak-based and bin-based enrichment in co-localization of proteins with putative RNA-DNA triplexes in HUVECs, K-562 cells, and for proteins identified by anti-dsDNA IP-MS. P-values derived by permutation-based analysis followed by Student’s T-test. **(d-e)** Peak-based and bin-based enrichment of IP-MS candidate proteins, stratified by functionally annotated STRINGdb clusters. **(f)** Proportions of putative RNA-DNA triplexes formed by classical triplex-forming non-coding RNAs that co-localize with candidate triplex-associated proteins. **(g)** Example of co-localization between a putative *MEG3-*DNA triplex and candidate triplex-associated proteins at the *ANKLE2* locus (chr12, hg38).

### HMGB2 is a MEG3-TGFBR1 RNA-DNA triplex interacting protein

*MEG3* has previously been reported to be a triplex-forming RNA^22^ and is also important for endothelial function^35^. *MEG3* was therefore used in the third screen to determine differences in protein binding between canonical and mismatched triplex interactions. To test which proteins associate with a defined RNA-DNA triplex, we implemented a modified version of the isolation of DNA-associated proteins (IDAP) strategy^36,37^, using a reconstituted triplex bait followed by quantitative MS (**Fig. 3a**). The bait consisted of the *MEG3* triplex-forming region (*MEG3*-TFR), labeled with psoralen and desthiobiotin, and its best characterized cognate triplex target site (TTS) *TGFBR1* incorporated into a pcDNA3.1+ plasmid. *MEG3*-TFR and *TGFBR1*-TTS are known to form RNA-DNA triplexes^22^. After incubation of the psoralen- and desthiobiotin-labeled *MEG3*-TFR with plasmids carrying the cognate *TGFBR1*-TTS, UVA-crosslinking was performed to stabilize the potential RNA-DNA complex, followed by incubation with nuclear extracts, streptavidin pulldown and subsequent LC-MS/MS analysis to identify *MEG3*-*TGFBR1* RNA-DNA-associated proteins (**Fig. 3a**).

**Figure 3.**
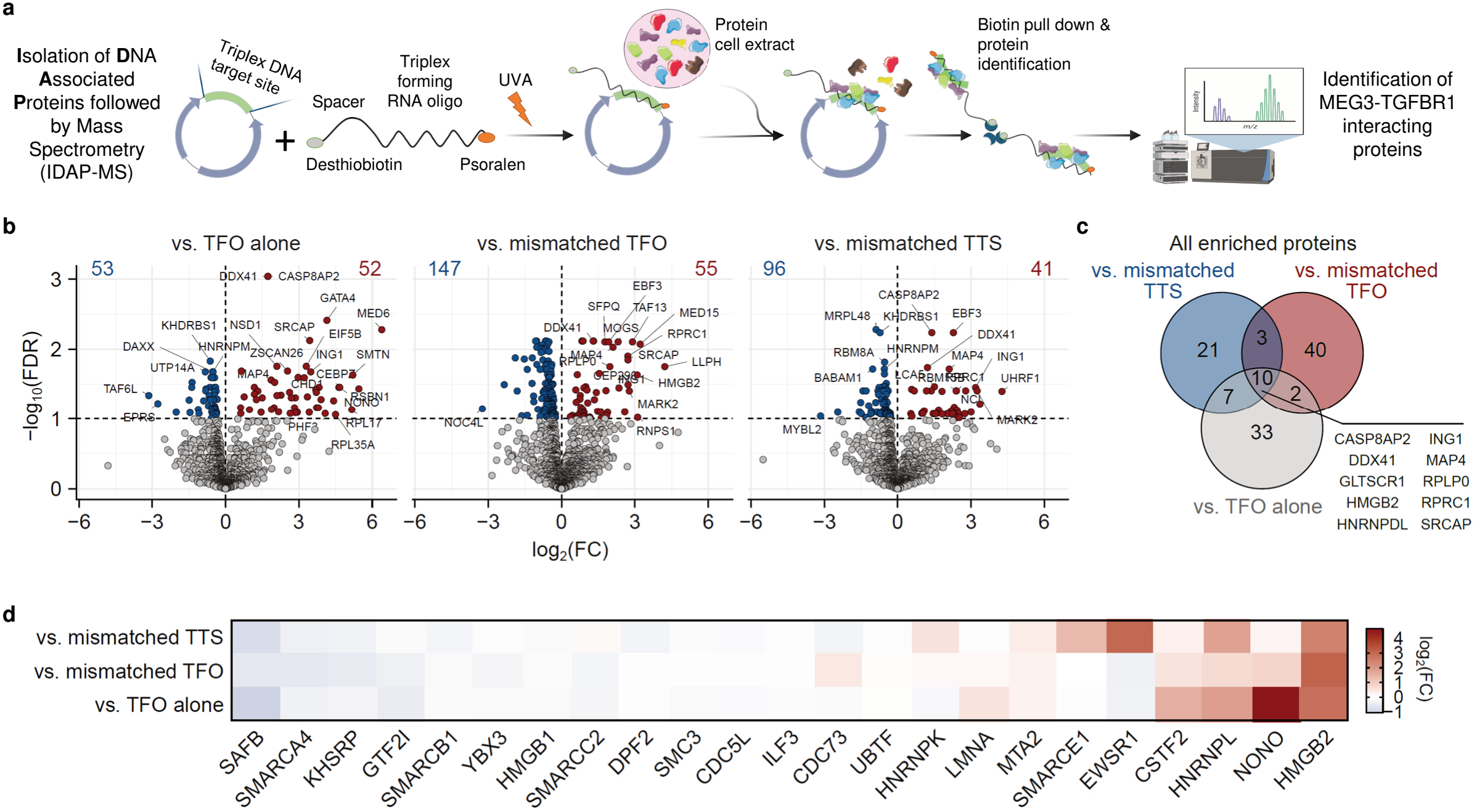
HMGB2 is enriched in *MEG3*-*TGFBR1* triplex pulldowns. **(a)** Isolation of DNA-associated proteins coupled to mass spectrometry (IDAP-MS) using a plasmid-encoded *TGFBR1* triplex target site (TTS) and a psoralen- and desthiobiotin-labelled *MEG3* triplex-forming region (TFR). After UVA crosslinking and incubation with nuclear extracts, associated proteins were recovered by streptavidin pulldown and identified by LC-MS/MS. **(b)** Differential comparison of protein abundance between canonical *MEG3* triplex IDAP vs. triplex forming oligonucleotide (TFO) alone, a mismatched TFO (*HIF1α-AS1*) with *TGFBR1* (TTS), and *MEG3* TFO with a mismatched (*EPHA2*) TTS. **(c)** Overlap of canonical triplex-enriched IDAP proteins versus each respective approach, with proteins common to all three comparisons annotated. **(d)** Log fold changes of proteins identified as candidate triplex-associated proteins by both anti-dsDNA + RNase H IP-MS and genomic co-localization approaches.

To exclude non-specific RNA- or DNA-driven protein binding, the well-known *MEG3*-*TGFBR1* triplex bait was compared against multiple controls. These included *MEG3*-TFR without DNA, *MEG3*-TFR with a mismatched *EPHA2*-TTS (which is known to be the TTS of *HIF1α-AS1*^18^), and *HIF1α-AS1*-TFR with a mismatched *TGFBR1*-TTS, alongside the *MEG3*-*TGFBR1* triplex condition. By statistically comparing the recovery of proteins in the triplex condition versus each control, proteins robustly associated with the canonical triplex could be identified (**Fig. 3b, Sup. Table 8**). Of 116 total proteins that were significantly enriched versus any control, only 10 demonstrated enrichment against all three (**Fig. 3c, Sup. Table 9**). Of these, only the HMG-box containing protein HMGB2 had been identified in each of the prior two analyses (**Fig. 3d, Sup. Table 10**), with other prior candidates not showing the same degree of enrichment for the triplex. Based on the enrichment of HMGB2 in the cognate triplex pulldown and its overlap with *MEG3*-associated genomic contacts, we therefore sought to confirm the interaction *ex vivo* by biochemical analyses.

### HMGB2 binds the specific MEG3-TGFBR1 RNA-DNA triplex directly

In order to study triplex binding of HMGB2, a simplified *ex vivo* system was established. First, we sought confirmation that *MEG3* indeed forms a triplex with *TGFBR1* DNA. In HUVECs, FISH-TYE665-labeled *MEG3*-TFR and FISH-6FAM-labeled *TGFBR1*-TTS colocalized in HUVEC nuclei, suggesting some proximity in cells (**Fig. 4a**). *Ex vivo*, as determined by EMSA, increasing concentrations of *MEG3*-TFR RNA produced a mobility-shifted complex of the 60 nucleotide (nt) *TGFBR1*-TTS DNA substrate reflecting triplex formation (**Fig. 4b**), consistent with the previously reported *MEG3*-*TGFBR1* interaction^22^. Also, when we used a 36mer *TGFBR1*-TTS as a hairpin to stabilize the duplex, complex formation was observed to form a triplex when incubated with *MEG3*-TFR RNA. Importantly, the complex persisted after RNase H treatment, whereas RNase A, as expected, disrupted it (**Fig. 4c**), demonstrating the well appreciated RNase H resistance of triplexes. We speculate that specific binding of a protein to this triplex should supershift the complex in the EMSA. Indeed, addition of recombinant HMGB2 to *MEG3*-TFR RNA generated a concentration-dependent supershifted complex, which was further supershifted by an anti-HMGB2 antibody. Addition of recombinant p65 protein, in contrast, which was used as a control, did not affect migration of the complex (**Fig. 4d**). Also, with the 28-nt *TGFBR1*-TTS bound *MEG3* triplex, HMGB2 supershifted the RNA-DNA triplex, and this was disrupted by proteinase K treatment (**Fig. 4e**). MST measurements detected concentration-dependent changes in the thermophoretic response of labeled HMGB2 upon titration of *MEG3*-TFR RNA or the *MEG3*-*TGFBR1* preparation, whereas *TGFBR1*-TTS DNA alone produced a distinct response (**Fig. 4f**). After having demonstrated the interaction of HMGB2 with the triplex *ex vivo*, we wondered whether co-occurrence can also be demonstrated in HUVEC. To study this, proximity ligation assays (PLA) were performed with digoxigenin-conjugated anti-*TGFBR1*-TTS oligos (detected by anti-digioxigenin), biotin-conjugated anti-MEG3-TFR oligos (detected by anti-biotin) and HMGB2-MYC-DDK (detected by anti-Flag). Nuclear PLA signals were observed for the *TGFBR1*-TTS:*MEG3*-TFR pair and for each oligonucleotide paired with HMGB2 (**Fig. 4g**). Collectively, we have obtained evidence that HMGB2 is a triplex-binding protein ex vivo that co-localizes with triplex sites in cells.

**Figure 4.**
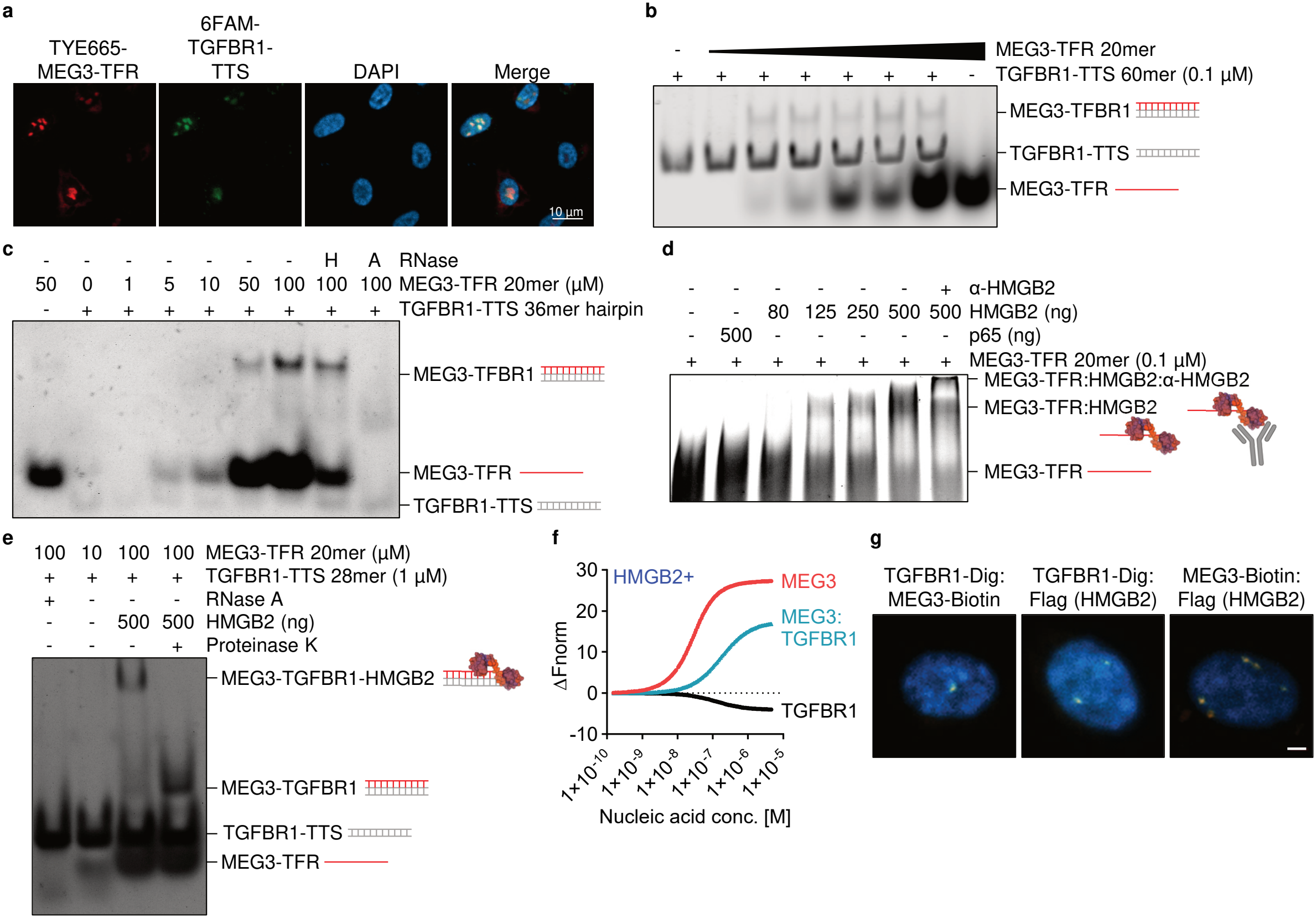
HMGB2 directly binds the *MEG3*-*TGFBR1* RNA-DNA triplex *in vitro*. **(a)** In situ hybridization of TYE665-labeled *MEG3*-TFR and 6FAM-labeled *TGFBR1*-TTS in HUVEC. DAPI represents the cell nucleus. Scale bar indicates 10 µm. **(b)** Electrophoretic mobility shift assay (EMSA) with increasing concentrations of the 20 nt *MEG3*-TFR RNA (0.1-10 µM) and the 60 nt *TGFBR1*-TTS DNA substrate (0.1 µM). **(c)** EMSA using a 36 nt *TGFBR1*-TTS hairpin (1 µM) and increasing *MEG3*-TFR concentrations (0-100 µM). RNase H (H) and RNase A (A) treatments were included as indicated. **(d)** EMSA of *MEG3*-TFR RNA (0.1 µM) with increasing amounts of recombinant HMGB2 (80-500 ng). Recombinant p65 (500 ng) served as a control, and an anti-HMGB2 antibody was added to assess the identity of the RNA-protein complex. **(e)** EMSA of *MEG3*-TFR RNA and a 28 nt *TGFBR1*-TTS DNA substrate (1 µM), with HMGB2 (500 ng), RNase A or proteinase K as indicated. Assigned nucleic-acid and nucleoprotein species are marked. **(f)** Microscale Thermophoresis (MST) of *MEG3*-TFR (red), *TGFBR1*-TTS (black) and *MEG3*-*TGFBR1* triplex (cyan) titrated against NHS-labeled HMGB2 protein. Fit values of normalized thermophoretic response is plotted against nucleic-acid concentration. **(g)** Proximity ligation assay (PLA) in HUVEC of Digoxigenin(Dig)-conjugated *TGFBR1*-TTS, biotin-conjugated *MEG3*-TFR and HMGB2-MYC-DDK (detected with anti-Flag). Yellow signals indicate PLA signals. Scale bar indicates 2 µm.

### HMGB2 stabilizes the MEG3-TGFBR1 RNA-DNA triplex

What could be the impact of HMGB2 on the *MEG3*-*TGFBR1* RNA-DNA triplex? Considering the low stability and melting temperature of triplexes *ex vivo*, the most appealing hypothesis would be that HMGB2 stabilizes the triplex, i.e., increases its melting temperature. Triplex melting can best be studied with the aid of circular dichroism (CD) spectroscopy^17^. For this, we compared the temperature-dependent CD spectra for DNA duplex (dsDNA hairpin, connected by a 4xT loop), RNA-DNA heteroduplex (formed by CT-rich ssDNA *TGFBR1*-TTS oligo, complementary to the *MEG3*-TFR RNA) and the RNA-DNA triplex at a 5-fold excess of *MEG3*-TFR RNA and derived melting points for the different interactions. The CD spectra of the 5:1 RNA-DNA triplex sample show the typical features for RNA-DNA triplexes^18,38,39^, which are two distinct positive maxima at 220 and 275 nm and two negative peaks at ∼210 nm and ∼240 nm. Additionally, both maxima shifted to lower wavelengths compared to RNA:DNA and DNA:DNA alone (blue shift) (**Fig. 5a**). A subsequent thermal melting assay indicated that the *MEG3*-*TGFBR1* triplex formation at a 5-fold excess of RNA over dsDNA yields two melting points: one at 43°C for the triplex and one at 79°C for the DNA duplex (**Fig. 5b**).

**Figure 5.**
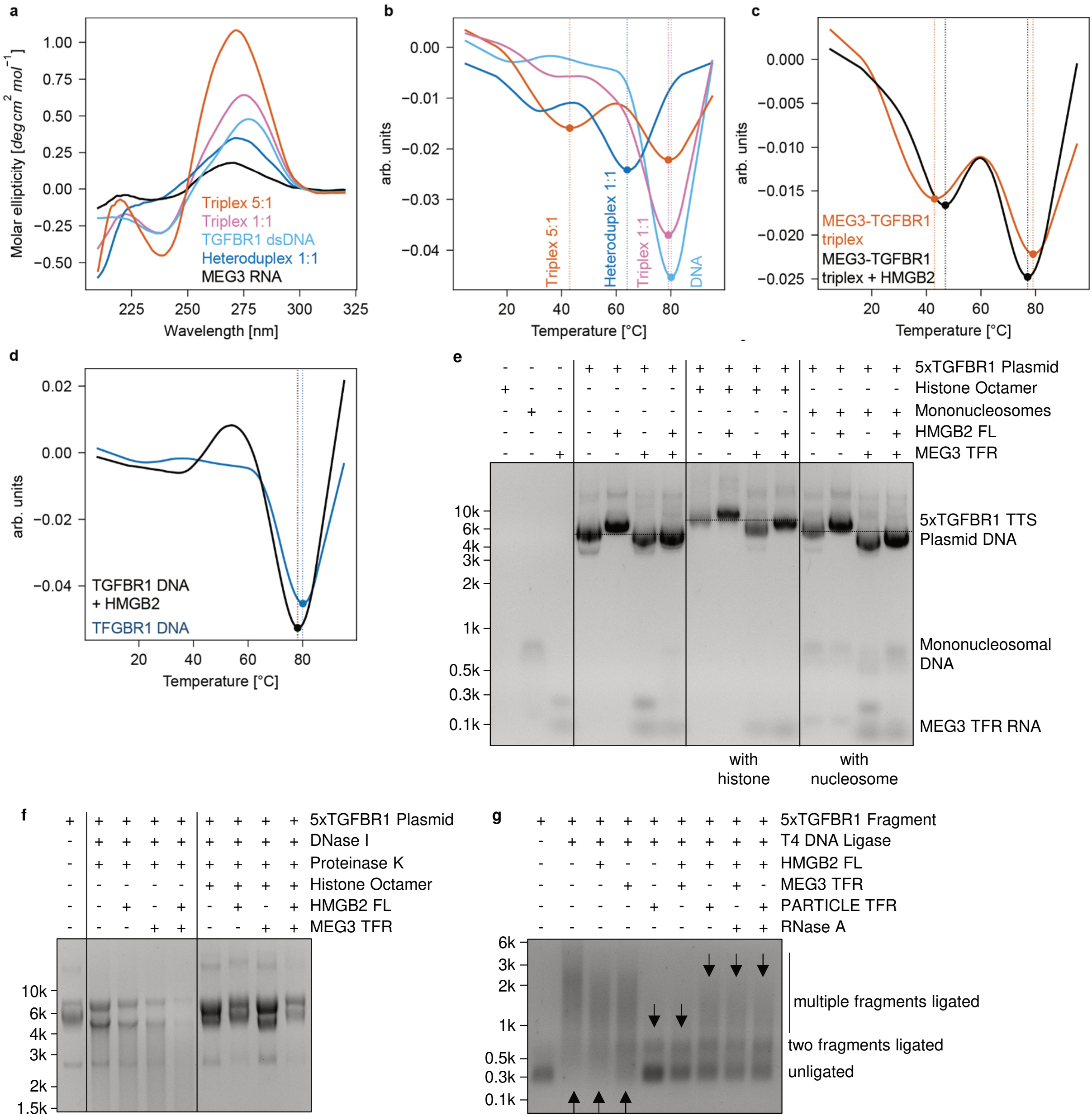
HMGB2 stabilizes the *MEG3*-*TGFBR1* RNA-DNA triplex *in vitro*. **(a)** Circular dichroism spectra of the *TGFBR1* DNA duplex (blue), the *MEG3*-TFR RNA (black), the heteroduplex (light blue), and *MEG3-TGFBR1* triplex (orange, ratio 5:1 of *MEG3*-*TGFBR1*; and purple, ratio 1:1 of *MEG3*-*TGFBR1*) measured at 298 K. Numbers indicate the ratios of RNA to DNA. Spectra recorded at 25°C. Buffer containing 25 mM HEPES, 50 mM NaCl and 10 mM MgCl_2_ at pH 7.4 was used, sample concentration of 1 eq is 8 µM. **(b)** Thermal melting assay of the *TGFBR1* DNA duplex (blue), the heteroduplex (light blue), the *MEG3*-*TGFBR1* RNA-DNA triplex (purple, ratio 1:1) and the *MEG3*-*TGFBR1* RNA-DNA triplex (orange, ratio 5:1). Melting assays were recorded from 5-95°C, in buffer containing 25 mM HEPES, 50 mM NaCl and 10 mM MgCl_2_ at pH 7.4, sample concentration of 1 eq is 8 µM. **(c)** Thermal melting assay of the *MEG3*-*TGFBR1* triplex alone (orange) and the *MEG3*-*TGFBR1* triplex plus HMGB2(1-186aa) (black) in 1:1 ratio. Melting assays were recorded from 5-95°C, in buffer containing 25 mM HEPES, 50 mM NaCl and 10 mM MgCl_2_ at pH 7.4, sample concentration of 1 eq is 8 µM. **(d)** Thermal melting assay of the *TGFBR1* DNA plus HMGB2(1-186aa) (black) in 1:1 ratio and the *TGFBR1* DNA alone (blue). Melting assays were recorded from 5-95°C, in buffer containing 25 mM HEPES, 50 mM NaCl and 10 mM MgCl_2_ at pH 7.4, sample concentration of 1 eq is 8 µM. **(e)** Agarose-gel analysis of a plasmid carrying five *TGFBR1*-TTS copies after incubation with full-length HMGB2 and *MEG3*-TFR RNA, with or without histone octamers or mononucleosomes, as indicated. The positions assigned to plasmid DNA, mononucleosomal DNA and *MEG3*-TFR RNA are marked. **(f)** DNA accessibility assay using the *TGFBR1*-TTS-containing plasmid and the indicated combinations of histone octamers, HMGB2 and *MEG3*-TFR. Samples were exposed to DNase I (0.005 U, 2 min), with Proteinase K treatment where indicated, and analyzed by agarose-gel electrophoresis. **(g)** T4 DNA ligase assay using a DNA fragment containing five *TGFBR1* TTS copies. Reactions contained HMGB2, *MEG3* TFR, noncognate *PARTICLE* TFR or RNase A, as indicated. After ligation reaction, PCR was performed and the products loaded onto an agarose gel.

To investigate whether HMGB2 affects the stability of the *MEG3*-*TGFBR1* RNA-DNA triplex, we expressed and purified recombinant HMGB2 in-house using a construct harboring HMGB2 without the acidic C-terminal tail (HMGB2 1-186 aa) (**Sup. Fig. 1a&b**) as the protein only folded well when the tail was deleted (for ^1^H-^15^N BEST-TROSY NMR spectra see **Sup. Fig. 1c**). The C-terminal tail is unstructured and, in the closely related protein HMGB1, is known to interact with linker histone H1^40^. In melting assays, addition of HMGB2 (1-186aa) indeed resulted in a stabilization of the RNA-DNA triplex as the melting point increased from 43°C to 47°C (**Fig. 5c**). On the other hand, DNA melting was slightly destabilized (79°C to 77°C, **Fig. 5d**), suggesting that some HMGB2 interaction with the dsDNA is also present. These results indicate that HMGB2 stabilizes the RNA-DNA triplex.

### HMGB2 alters DNA accessibility of the MEG3-TGFBR1 RNA-DNA triplex

To study potential functional consequences on chromatin binding *ex vivo*, additional gel shift experiments were performed. The plasmid harboring 5x the TTS of *TGFBR1* changed its electrophoretic mobility upon incubation with recombinant full-length HMGB2, *MEG3*-TFR and histone octamers, with patterns distinct from reactions containing preassembled mononucleosomes (**Fig. 5e**). To investigate the DNA accessibility of the complex, DNase I assays were performed in the presence and absence of histone octamers. Histone octamers bind *MEG3*-TFR, HMGB2 as well as the complex-forming products, whereas the combination of HMGB2 and *MEG3*-TFR increased DNA accessibility most strongly as shown by greater susceptibility to DNase I relative to the histone-containing controls (**Fig. 5f**). In a T4 DNA ligase assay that investigates differences in DNA bending, a fragment of the pcDNA3.1+TGFBR1-5xTTS with the ability to form higher and multiple ligation products was used. Addition of HMGB2 and *MEG3*-TFR together reduced the accumulation of higher-order ligation products of *TGFBR1*-5xTTS after PCR, whereas either component alone had little effect. This alteration of ligation-dependent products was not maintained after RNase A treatment or when *MEG3*-TFR was replaced with non-cognate *PARTICLE*-TFR (**Fig. 5g**). These results support the finding that HMGB2 stabilizes *MEG3*-*TGFBR1* RNA-DNA triplex formation in the presence of histone octamers to increase DNA accessibility and allow DNA bending measured as ligation-dependent product patterns of the *TGFBR1* triplex target site *in vitro*.

### Perturbation of HMGB2 and MEG3 has similar consequences on triplex-mediated expression for TGFB-associated genes

The stabilizing effect of HMGB2 on the reconstituted triplex might suggest that triplex-dependent modulation of gene expression is facilitated by HMGB2 *in vivo* as well. The *MEG3*-*TGFBR1* RNA-DNA triplex has been linked previously to the regulation of the TGFβ pathway^22^. To examine the effects of *MEG3* and HMGB2 perturbation in HUVEC, knockdown and overexpression experiments were performed. An siRNA-mediated knockdown of *MEG3* increased *TGFBR1* and *TGFB2* mRNA abundance (**Fig. 6a**). Conversely, overexpression of full-length *MEG3* reduced *TGFBR1* expression. Importantly, a 437-nt N-terminal deletion mutant of *MEG3* lacking the TFR and thus the ability to form triplexes failed to reproduce this repression (**Fig. 6b&c, Sup. Fig. 2a**). These data support a contribution of the *MEG3* N-terminal region containing the TFR to the repression of *TGFBR1* and *TGFB2* mRNA. Next, we performed an siRNA-mediated knockdown of HMGB2 (**Fig. 6d**). As determined by RNAseq and RT-qPCR, HMGB2 depletion, similar to *MEG3* depletion, increased *TGFBR1* and *TGFB2* expression (**Fig. 6e&f, Sup. Table 11**). A second HMGB2-targeting siRNA also increased *TGFBR1* and *TGFB2* mRNA (**Sup. Fig. 2b**). Conversely, overexpression of HMGB2-MYC-DDK reduced both *TGFBR1* and *TGFB2* mRNA, but did not alter *MEG3* RNA expression (**Fig. 6g&h**). These data support that HMGB2 contributes to RNA-DNA triplex-dependent gene expression on a functional level.

**Figure 6.**
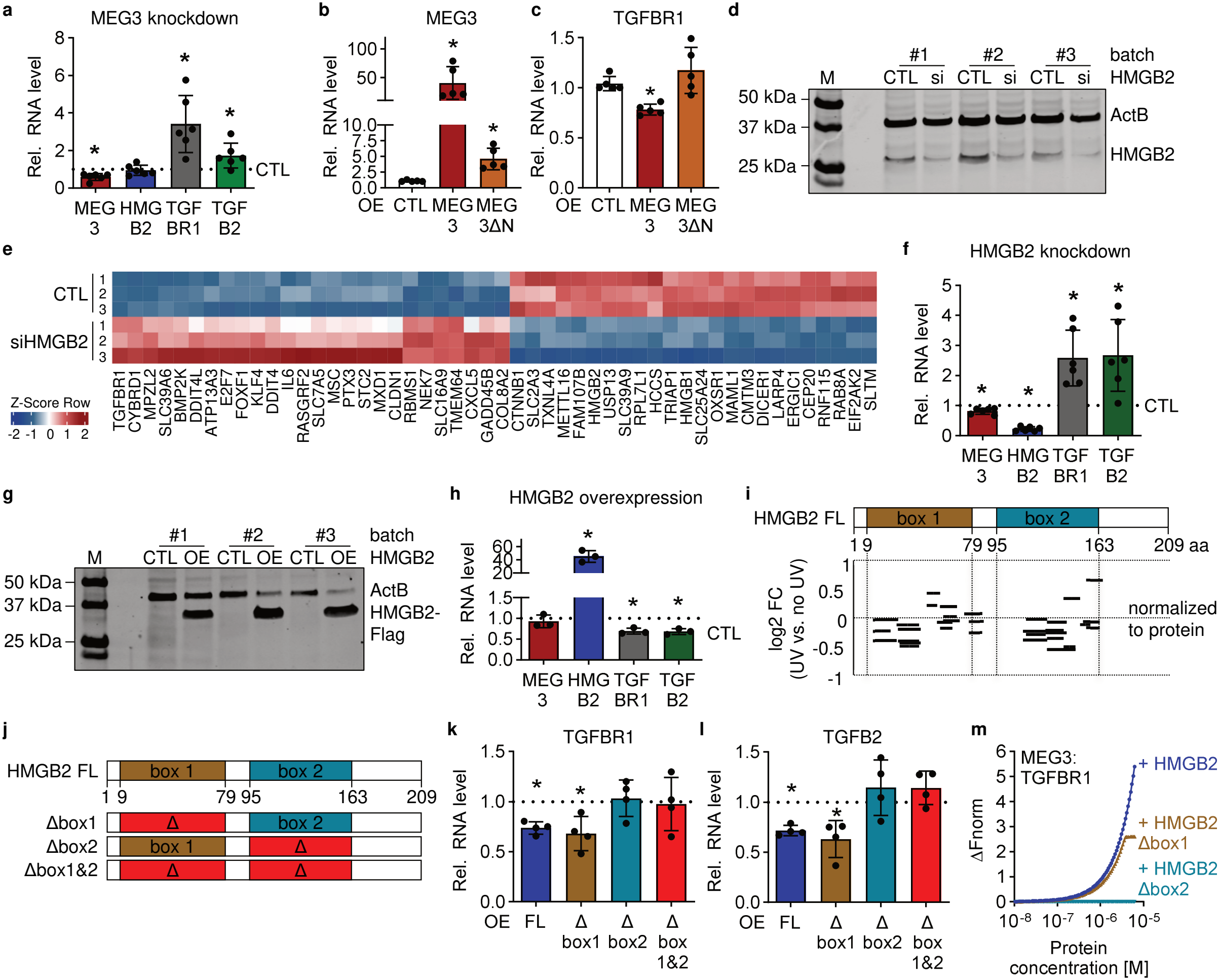
Deletion of HMGB2-box2 or *MEG3* N-terminus containing the TFR abolishes the suppressive effects of HMGB2 and *MEG3* on *TGFBR1* and *TGFB2* gene expression. **(a)** Relative *MEG3*, *HMGB2*, *TGFBR1* and *TGFB2* RNA levels measured by RT-qPCR after *MEG3* knockdown in HUVEC. Scrambled siRNA served as negative control (CTL) and was set as 1 (dashed line). n=6; paired t-test. **(b&c)** Relative RNA level of *MEG3* (b) and *TGFBR1* (c) by RT-qPCR 24 h after overexpression (OE) of full length *MEG3* (pCI-MEG3) or *MEG3* mutant with an N-terminal deletion (pCI-MEG3-del5, MEG3ΔN) in HUVEC for 24 h. An empty plasmid served as negative CTL. n=5, paired t test. **(d)** Western blot analysis of three different HUVEC batches (#1, 2 and 3) after siRNA-mediated knockdown of HMGB2 in HUVEC. Anti-HMGB2 is shown. Anti-β-actin (ActB) served as loading control. M, Marker. **(e)** Heat map of the 50 top-ranked differentially expressed genes after siRNA-mediated knockdown of *HMGB2* in three different HUVEC batches. **(f)** Relative RNA level of *MEG3*, *HMGB2*, *TGFBR1* and *TGFB2* by RT-qPCR after siRNA-mediated knockdown of *HMGB2* in HUVEC. Scrambled siRNA served as negative control (CTL) and was set as 1 (dashed line). n=6; paired t-test. **(g)** Western blot analysis of three different HUVEC batches (#1, 2, and 3) after overexpression (OE) of pCMV6-HMGB2-MYC-DDK in HUVEC. Anti-Flag detecting HMGB2’s DDK tag is shown. Anti-β-actin (ActB) served as loading control. M, Marker. **(h)** Relative RNA level of *MEG3*, *HMGB2*, *TGFBR1* and *TGFB2* by RT-qPCR after overexpression (OE) of pCMV6-HMGB2-MYC-DDK in HUVEC for 24 h. pCMV6-Entry served as negative CTL and was set as 1 (dashed line). n=3, paired t test. **(i)** Mass spectrometry-based nucleic-acid domain interaction mapping after immunoprecipitation of HMGB2 with anti-HMGB2 antibodies. Peptides whose identification is reduced upon UV are probably RNA-protected. Peptide abundances were normalized to HMGB2 protein abundance and expressed as log₂ fold changes (UV versus no UV). Horizontal lines indicate peptide sequence positions. n=3. **(j)** Scheme of the individual HMGB2 deletion mutants used. Red indicates deleted (Δ) regions and numbers indicate amino acid positions. **(k&l)** Relative RNA level of *TGFBR1* (k) and *TGFB2* (l) by RT-qPCR after overexpression (OE) of pcDNA3.1+-HMGB2 full length (FL), HMGB2 Δbox1, HMGB2 Δbox2 or HMGB2 Δbox1&2 in HUVEC for 24 h. An empty pcDNA3.1 served as negative CTL and was set as 1 (dashed line). n=4, paired t test. **(m)** MST binding curves for HMGB2 (blue), HMGB2Δbox1 (orange), and HMGB2Δbox2 (cyan) (all purified from pcDNA3.1+derived HMGB2 plasmids), titrated against a fluorescent *MEG3* TFR-*TGFBR1* TTS preparation. The fit values of the normalized thermophoretic response is plotted against protein concentration. Error bars are defined as mean ± SD. ∗*p* < 0.05.

### Deletion of HMG-box 2 impairs HMGB2-dependent gene repression

To identify which HMGB2 elements contribute to this effect, we performed a mass spectrometry-based nucleic acid-domain interaction mapping after immunoprecipitation of HMGB2 with anti-HMGB2 antibodies, comparing trypsin-digested peptides of HMGB2 identified with or without UV crosslinking. The results indicated that both HMG-boxes bind nucleic acids (**Fig. 6i, Sup. Tables 12&13**). Furthermore, HMGB1 was recovered at much lower levels (maximum 1.85%) than HMGB2, supporting predominant recovery of HMGB2 (**Sup. Table 14**). To dissect which HMG-box of HMGB2 contributes to the gene regulatory effects, we compared full-length HMGB2 with constructs lacking HMG-box 1, HMG-box 2 or both HMG-boxes (**Fig. 6j**). After purification (**Sup. Fig. 2c&d**), correct and domain-independent folding of the mutants was demonstrated by 2D NMR BEST-TROSY (¹H-¹⁵N BEST-TROSY, **Sup. Fig. 3-5**) and correct expression was demonstrated by IP-Western blot (**Sup. Fig. 6a&b**). None of the mutants affected *MEG3* expression (**Sup. Fig. 6c-e**). Deletion of HMG-box 2 or both HMG-boxes, however, prevented the reductions in *TGFBR1* and *TGFB2* mRNA observed with full-length HMGB2. In contrast, HMG-box 1 deletion retained repressive activity (**Fig. 6k&l**). In MST experiments with fluorescently labeled *MEG3*-*TGFBR1* RNA-DNA triplex, HMGB2 and HMGB2Δbox1 produced concentration-dependent responses, whereas HMGB2Δbox2 produced little change in the thermophoretic signal over the tested concentration range (**Fig. 6m**). These findings support a contribution of HMG-box 2 to HMGB2 association with the *MEG3*-*TGFBR1* RNA-DNA triplex and to its effects on gene expression.

## Discussion

In this study, we set out to identify triplex-interacting proteins. We observed that among potential candidates HMG-box-containing proteins were enriched with particularly strong evidence for HMGB2 as an RNA-DNA triplex-associated protein, as demonstrated with complementary proteomic, genomic and biochemical approaches for the *MEG3*-*TGFBR1* triplex. Thermal melting analysis revealed that HMGB2 increased the melting temperature of the *MEG3*-*TGFBR1* triplex from 43°C to 47°C. Knockdown, overexpression and domain-deletion experiments further demonstrate that HMGB2 facilitates triplex-dependent gene expression in HUVEC through its HMG-box2 domain. Together, these findings support a model in which HMGB2 provides an architectural and stabilizing contribution to the *MEG3*-*TGFBR1* RNA-DNA triplex.

The discovery strategy utilized several complementary approaches. It distinguished proteins enriched after RNase H treatment, proteins co-localizing with putative triplex sites and proteins recovered with a defined triplex bait. HMGB2 was the only protein identified across all three analyses, advocating its prioritization for biochemical characterization. HMGB proteins are known to alter DNA flexibility through transient contacts, providing an established basis for their architectural activity^41^. HMGB2 also contributes to genome organization, as its depletion alters CTCF distribution and chromatin looping in senescence models^42^. Our findings extend this architectural context to RNA-DNA assembly and provide a basis for investigating whether other HMG-box proteins share this activity.

Our data support a direct HMGB2 association with both *MEG3* RNA and the *MEG3*-*TGFBR1* RNA-DNA triplex. The thermal melting data support stabilization of the reconstituted triplex by the HMG-box-containing core. Association with the combined preparation can arise through contacts with RNA, DNA or a composite surface. Selective recognition of Hoogsteen geometry therefore remains a distinct question. Quantifying affinities and stoichiometry across matched RNA, DNA, triplex and noncognate substrates would clarify the contribution of triplex assembly to HMGB2 binding.

The HMG-box 2 of HMGB2 provides a functional connection between the biochemical and transcriptional observations. Its deletion reduced the thermophoretic response measured in MST assays and abolished repression of *TGFBR1* and *TGFB2*, whereas the HMG-box 1 deletion retained activity. This asymmetry implicates HMG-box 2 within the intact protein but does not establish it as an isolated triplex-recognition domain. NMR spectra support preservation of the remaining domain fold in the purified HMGB2(1-186) deletion constructs, and immunoblotting confirms expression of the cellular deletion constructs. Their subcellular localization and arrangement of nucleic-acid contacts remain to be established. Point mutations that preserve protein structure and localization would help distinguish direct nucleic-acid contacts from broader effects of domain deletion.

The reconstituted assays place HMGB2-*MEG3* binding in a histone-containing context. Histone octamers bound the *TGFBR1*-TTS plasmid, and HMGB2 and *MEG3* together increased its DNA accessibility. HMGB2 and MEG3 also altered ligation-dependent product patterns, consistent with RNA-dependent changes in DNA organization. These findings are in line with current literature on HMGB1 interacting with the N-terminal tail of histone H3 through its acidic C-terminal tail^43^. In turn, H3 tails can stabilize RNA-DNA triplexes close to nucleosomal DNA entry-exit sites^25^. Therefore, the data suggest that DNA architecture and histone contacts could jointly influence RNA-DNA assemblies. Whether histone contacts contribute to HMGB2-dependent triplex stabilization remains to be tested.

*MEG3* and HMGB2 perturbation had similar effects on *TGFBR1* and *TGFB2* expression, consistent with a shared contribution to their regulation. *MEG3* has been linked to PRC2 recruitment at distal regulatory elements^22^, and HIF1α-AS1 provides another example of triplex-associated recruitment of a repressive chromatin complex named HUSH^18^. HMGB2 could contribute an architectural step that enables assembly of regulatory proteins at RNA-DNA triplexes. In this model, increased accessibility could facilitate recruitment of repressive factors, whose identity and occupancy at the endogenous locus remain to be determined. The *MEG3* N-terminal deletion experiment supports a contribution of the deleted region to repression, but removes a 437 nt region that extends beyond the short TFR and yields lower RNA expression than the full-length construct. Its loss of repressive activity therefore cannot be assigned exclusively to disruption of triplex formation.

The present study has limitations that are important for defining the next steps. RNase H treatment and genomic co-occurrence nominate candidate factors but do not selectively identify triplex-bound proteins. RNase H removes R-loops but does not actively select for RNA-DNA triplexes^1^ as an RNA-DNA triplex-specific antibody would. Changes in recovery after RNase treatment may reflect altered complex organization or newly accessible DNA-binding sites. Likewise, probe-based PLA demonstrates proximity under the assay conditions but does not establish the composition or geometry of an endogenous ternary complex. Locus-specific analysis of endogenous *MEG3* and HMGB2 occupancy, combined with targeted disruption (e.g., CRISPR KO) and rescue of the relevant triplex-forming sequences, would test whether the biochemical association explains gene regulation in cells. Quantitative binding measurements should establish stoichiometry.

Together, our study identifies HMGB2 as an RNA-DNA triplex-associated protein that increases the thermal stability of a reconstituted *MEG3*-*TGFBR1* triplex and has linked effects on endothelial gene expression and DNA organization. HMG-box 2 contributes to both triplex association and gene repression. The resulting framework provides a basis for dissecting how RNA-directed targeting and DNA architecture cooperate in local chromatin regulation.

## Materials and Methods

### Materials

The following chemicals were used: Human recombinant VEGF-A 165 (R&D, 293-VE), RNase A (Thermo Fisher Scientific, EN0531), RNase H (NEB, M0297L), Recombinant Human HMGB2 protein (Abcam, ab109962), NF-kB p65 Protein, Human, Recombinant (aa 1-306, GST) (Target Mol, TGM-TMPY-02387-100ug) and recombinant Proteinase K (Thermo Fisher Scientific, EO0491). The following antibodies were used: Anti-beta-actin (Sigma-Aldrich, A1978), Anti-dsDNA [35I9 DNA] (Abcam, ab27156), Anti-HMGB2 (Abcam, ab67282), Anti-Biotin antibody [Hyb-8] (Abcam, ab201341), Digoxigenin Recombinant Rabbit Monoclonal Antibody (9H27L19) (Invitrogen, 700772) and Anti-Flag (Merck, F7425).

### Cell culture

Pooled human umbilical vein endothelial cells (HUVECs) were purchased from PromoCell (C-12203, Lot No. 474Z010, 471Z011, 466Z022, 510Z020, 518Z025, 511Z011, Heidelberg, Germany) and originate from the vein of the umbilical cord of pooled donors (474Z010: 2 males, 1 female; 471Z011: 2 males, 2 females; 466Z022: 2 males, 1 female; 510Z020: 2 males, 1 female; 518Z025: 2 males, 1 female; 511Z011: 1 male, 2 females). HUVECs were cultured in a humidified atmosphere of 5% CO_2_ at 37 °C. Gelatin-coated (Sigma-Aldrich, G1890, USA) dishes were used to culture the cells. Endothelial growth medium (EGM), consisting of endothelial basal medium (EBM) supplemented with human recombinant epidermal growth factor (EGF), EndoCGS-Heparin (PeloBiotech, Germany), 8% fetal calf serum (FCS) (S0113, Biochrom, Germany), penicillin (50 U/ml) and streptomycin (50 µg/ml) (15140-122, Gibco/Life Technologies, USA) was used. For each experiment, at least three different batches of HUVEC from passage 3 were used.

For IDAP, HEK-293 (293, ATCC, CRL-1573) cells were used to harvest nuclear cell extracts. HEK-293 were cultured in DMEM (Gibco) supplemented with 10% fetal bovine serum (FBS) and 1% Pen-Strep in a humidified atmosphere of 5% CO_2_ at 37°C.

### RNA isolation, reverse transcription and RT-qPCR

Total RNA isolation was performed with the RNA Mini Kit (Bio&Sell). Reverse transcription was performed with SuperScript III Reverse Transcriptase (Thermo Fisher) and oligo(dT)23 together with random hexamer primers (Sigma). CopyDNA amplification was measured with RT-qPCR using iTaq Universal SYBR Green Supermix and ROX as reference dye (Bio-Rad, 1725125) in an AriaMX cycler (Agilent). Relative expression of target genes was normalized to *beta-Actin* or *18S* ribosomal RNA. Expression levels were analyzed by the delta-delta Ct method with the AriaMX qPCR software (Agilent). Oligonucleotides used for amplification are listed in Table 1.

**Table 1.**
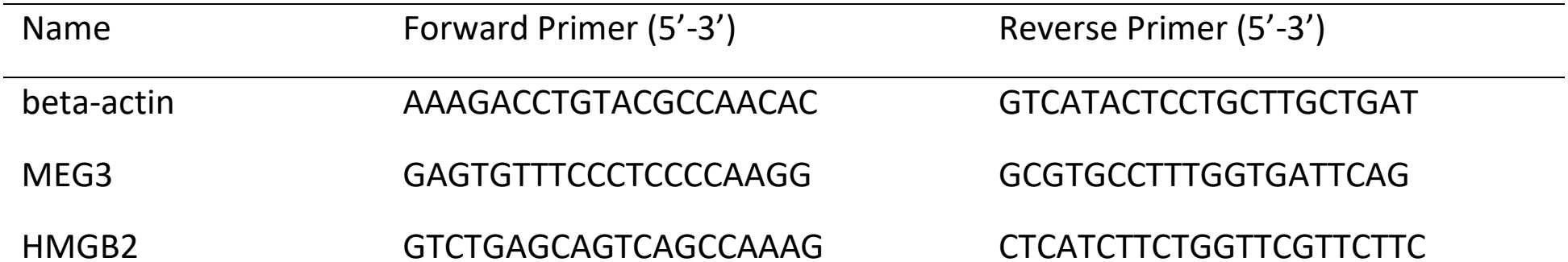
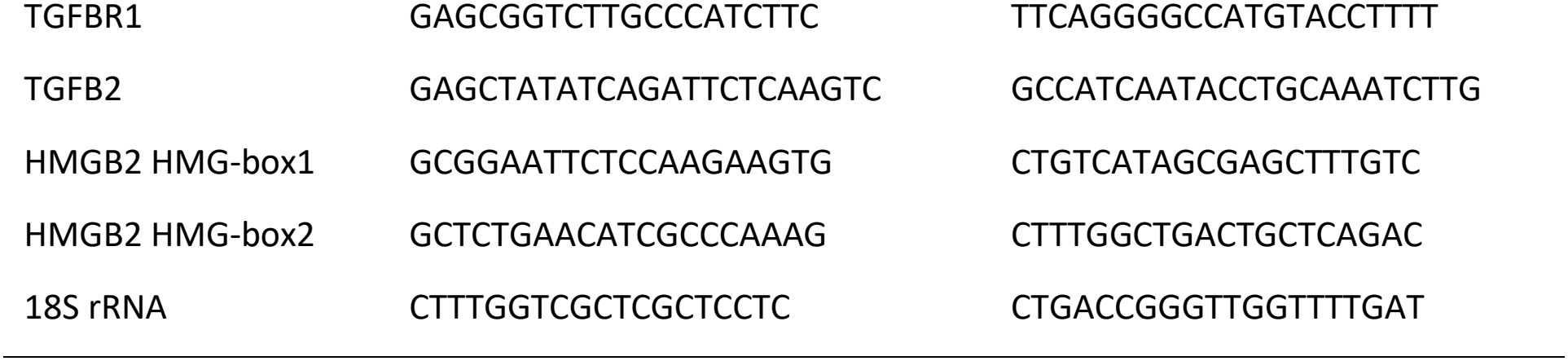
List of primers for RT-qPCR.

### siRNA-mediated knockdown and overexpression procedures

For small interfering RNA (siRNA) treatments, HUVECs (80-90% confluent) were transfected with Lipofectamine RNAiMAX transfection reagent according to the instructions provided by Thermo Fisher Scientific (Frankfurt, Germany). The following siRNAs were used: siMEG3 (Thermo Fisher Scientific, HSS167136), siHMGB2 (Thermo Fisher Scientific, HSS104854 and HSS104855). As negative control, scrambled Stealth RNAi™ Med GC (Life Technologies) was used. All siRNA experiments were performed for 48 h.

For overexpression, transfection of the plasmids was performed by electroporation. HUVECs were resuspended in electroporation E2 buffer and plasmids were electroporated into the cells using the NEON electroporation system (Invitrogen) with four impulses (1400 V and 20 ms per pulse). The next day, fresh full growth medium was added. Cells were incubated for 24 h and subsequently prepared for the next experiments.

### HMGB2 and MEG3 plasmids

pcDNA3.1+HMGB2-MYC-DDK full length (FL), pcDNA3.1+HMGB2-Δbox1-MYC-DDK, pcDNA3.1+HMGB2-Δbox2-MYC-DDK and pcDNA3.1+HMGB2-Δbox1&2-MYC-DDK were custom-designed and purchased from Biomatik (Canada). pcDNA3.1+HMGB2-MYC-DDK full length (FL) contained all amino acids (aa) from HMGB2 (1-209 aa), pcDNA3.1+HMGB2-Δbox1-MYC-DDK contained all aa except HMG-box1 (deletion of aa 9-79), pcDNA3.1+HMGB2-Δbox2-MYC-DDK contained all aa except HMG-box2 (deletion of aa 95-163), and pcDNA3.1+HMGB2-Δbox1&2-MYC-DDK contained all aa except HMG-box1 and HMG-box2 (deletion of aa 9-79 and aa 95-163). pCMV6-HMGB2-MYC-DDK was obtained from Origene (RC200750).

pCI-MEG3 was a gift from Anne Klibanski (Addgene plasmid #44727; http://n2t.net/addgene:44727; RRID:Addgene_44727) ^44^. Also, pCI-MEG3-del5 was a gift from Anne Klibanski (Addgene plasmid #44732; http://n2t.net/addgene:44732; RRID:Addgene_44732) ^44^ and had a 437-nt deletion at the 5’-end, thereby deleting the TFR, exon 1, exon 2 and the first 242 nt of exon 3.

### Nuclear lysis, protein isolation and western analyses

For nuclear isolation, cells were resuspended in buffer A (10 mM HEPES pH 7.6, 10 mM KCl, 0.1 mM EDTA pH 8.0, 0.1 mM EGTA pH 8.0, 1 mM DTT, 40 µg/ml PMSF) and incubated on ice for 15 min. Nonidet was added to a final concentration of 0.75% and cells were centrifuged (1 min, 4 °C, 17,000 g). The pellet was washed twice in buffer A, lysed in buffer C1 (20 mM HEPES pH 7.6, 400 mM NaCl, 1 mM EDTA pH 8.0, 1 mM EGTA pH 8.0, 1 mM DTT, 40 µg/ml PMSF) and centrifuged (5 min, 4 °C, 17,000 g). The supernatant was used for subsequent experiments.

For western analysis, protein concentrations of the supernatant were determined with the Bradford assay. The cell extract was boiled in Laemmli buffer and equal amounts of protein were separated with SDS-PAGE. The gels were blotted onto a nitrocellulose membrane and blocked in Rotiblock (Carl Roth, Germany). After incubation with the primary antibody, infrared-fluorescent-dye-conjugated secondary antibodies (Licor, Bad Homburg, Germany) were used and signals detected with an infrared-based laser scanning detection system (Odyssey Classic, Licor, Bad Homburg, Germany). Images were acquired with the Image Studio Ver 5.2 software (Licor).

### Immunoprecipitation (IP) experiments

3x10^6^ HUVECs were used per sample. Nuclear extraction was performed using buffer A (10 mM Hepes pH 7.9, 10 mM KCl, 0.1 mM EDTA, 0.1 mM EGTA, H_2_O) and buffer C (20 mM Hepes pH 7.9, 0.4 M NaCl, 1 mM EDTA, 1 mM EGTA, H_2_O) and 10% of the nuclear extract was retained as input. Prior to immunoprecipitation, the nuclear extract of the samples was pre-cleared with 10 µl Protein A and Protein G Dynabeads™ (Invitrogen). The samples were then incubated with the appropriate antibody for 12 h at 4°C. The antibodies and concentrations used were as follows: Anti-IgG (Diagenode, C15400001, 3 µg), Anti-dsDNA [35I9 DNA] (Abcam, ab27156, 3 µg). The antigen-antibody complex was then incubated with 30 µl Protein A and Protein G Dynabeads™ for 2 h, followed by three washes with buffer C. For RNase treatment, the beads of each sample were incubated for 30 min at 37°C in a buffer containing 20 mM Tris-HCl, 150 mM NaCl, 2 mM EDTA, H_2_O and 10 µl RNase A, or for RNase H the same buffer without EDTA but with 3 mM MgCl_2_, followed by washing with 20 mM Tris-HCl solution. Sample preparation for LC-MS analysis was performed as described in the LC/MS workflow.

Pre-processed anti-dsDNA IP-MS data were subjected to statistical analysis to compare RNase H-treated vs. untreated samples using limma (v3.66.0) ^45^. As a result, RNase H-enriched and -depleted proteins could be identified using a false discovery rate (FDR) threshold of 0.05. These proteins were subsequently subjected to domain enrichment analysis by using InterProScan (v5.78-109.0) ^46^ to scan differentially regulated protein sequences for recognized UniProt domains, and subsequently computing relative enrichment in domain occurrence relative to protein sequences showing no significant change in abundance following RNase H treatment. Domain occurrence was normalized to the length of each group of proteins in amino acids to account for variation in set size and protein length. Finally, RNase H-enriched proteins were subjected to STRINGdb (v2.22.0) ^47^ network analysis in R. From the resulting network, clusters were identified by Louvain clustering, which were annotated to functional protein groups by subjecting each cluster of proteins to gene set enrichment analysis using gprofiler2 (v0.2.4) ^48^.

The anti-Flag IPs (Merck, F7425, 2 µg) after overexpression of the HMGB2 mutant plasmids were performed as described above except that no RNase treatment was performed and elution was done in Laemmli buffer (95°C, 5 min).

For native elution of overexpressed pcDNA3.1+derived HMGB2 mutant proteins, plasmids were overexpressed in HEK cells via Lipofectamine 2000 (Invitrogen) according to the manufacturer’s specifications. After 24 h, cells were washed with ice-cold PBS and scraped with RIPA lysis buffer (1x TBS Nappi Naf, 1 % deoxycholate, 1 % Triton, 0.1 % SDS). Cells were transferred into centrifugation tubes, vortexed, and centrifuged for 10 min at 17,000 g. Supernatant was put into a new centrifugation tube and protein concentration was assessed with Bradford reagent (Roth) in a 96-well plate. 10% of cell extract was saved as input. Prior to immunoprecipitation, the nuclear extract of the samples was pre-cleared with 10 µl Protein A and Protein G Dynabeads (Invitrogen). The samples were then incubated with the appropriate antibody for 12 h at 4°C. The antibodies and concentrations used were as follows: Anti-Flag (Merck, F7425, 2 µg) and Anti-DYKDDDDK Epitope Tag (Novus Biologicals, NB600-344, 1 µg). The antigen-antibody complex was then incubated with 50 µl Protein A and Protein G Dynabeads for 2 h, supernatant was saved as Post-IP fraction, and the beads were washed three times with RIPA buffer. Before protein elution, beads were washed two times with a low salt buffer (50 mM Tris-HCl, pH 7.4, 150 mM NaCl, 1 mM EDTA, 0.1 % NP-40), once with a high salt buffer (50 mM Tris-HCl, pH 7.4, 300 mM NaCl, 1mM EDTA, 0.1 % NP-40) and washed once more with the low salt buffer. Proteins were eluted by adding 50 µl of 100 mM Glycine-HCl (pH 2.5), vortexing for 5 sec and incubating at RT for 5 min. Centrifugation tubes were put onto a magnetic rack and supernatants were transferred into centrifugation tubes containing 5 µl of 1 M Tris-HCl (pH 8.3). Protein concentration was assessed by Nanodrop (Thermo Scientific). Post-Elution fraction was performed in Laemmli buffer (95°C, 5 min).

### Genomic co-localization analyses of proteins and putative RNA-DNA triplexes

Putative RNA-DNA triplexes were identified by intersecting predicted RNA-DNA triplexes from the TripLexicon database ^14^ with Red-C ^27,28^ RNA-DNA interactions were called using RADIAnT ^49^. This was performed for both HUVECs and K-562 cells, with respective Red-C datasets. Putative triplexes were interactions where a non-coding RNA was both predicted and measured to be associated with the same 50 kb region of the genome. The protein-binding profiles of these putative triplex regions were subsequently compared to non-triplex regions by intersecting the regions with all publicly available ChIP-seq data, as available from ChIP-Atlas ^29^, for the respective cell type. Using a permutation-based approach, triplex and non-triplex regions were recursively sampled and assessed for the occurrence of ChIP-seq peaks for available factors. This approach permitted the computation of a relative enrichment of factor peak occurrence at triplex regions from both ChIP-seq peak perspectives, which was statistically assessed using pairwise t tests per factor. Resulting P-values were subsequently adjusted for multiple testing using the Benjamini-Hochberg method. Using these results, the relative enrichments in protein-triplex colocalization could be assessed for each functional protein group identified in the previous IP-MS experiment.

By considering the putative triplexes of individual ncRNAs, the proportion of triplex regions bound by candidate IP-MS/colocalization proteins could also be assessed. To verify the extent of the colocalization, the coverage tracks of respective factors were also downloaded from ChIP-Atlas and compared to both predicted RNA-DNA triplexes and statistically significant Red-C interactions.

### Cloning of triplex target sites into pcDNA3.1 and isolation of DNA-associated proteins

To perform Isolation of DNA-associated proteins (IDAP) experiments, plasmids containing the *TGFBR1* (pcDNA3.1+5xTGFBR1-TTS) and *EPHA2* triplex target sites (TTS) (pcDNA3.1+5xEPHA2-TTS) were cloned by Gibson Assembly. First, pcDNA3.1+ was digested with MluI (Thermo Scientific, #FD0564) and BamHI (Thermo Scientific, #FD0054) to remove the CMV and T7 promoters. In parallel, dsDNA oligonucleotides purchased from Merck containing 5x the TTS of TGFBR1 (5’-CGC GAC GCG TAG AGA GAG GGA GAG AGA GAG AGA GGG AGA GAG AGA GAG AGG GAG AGA GAG AGA GAG GGA GAG AGA GAG AGA GGG AGA GAG GGA TCC GAT C-3’) or EPHA2 (5’-ACG CGA CGC GTA GAG GGT AAG GAG ATA GGA GAA ACC AGA GGG TAA GGA GAT AGG AGA AAC CAG AGG GTA AGG AGA TAG GAG AAA CCA GAG GGT AAG GAG ATA GGA GAA ACC AGA GGG TAA GGA GAT AGG AGA AAC CGG ATC CGA TC-3’) were digested with MluI (Thermo Scientific, #FD0564) and BamHI (Thermo Scientific, #FD0054). Second, ligation was performed with NEBuilder HiFi DNA Assembly Master Mix according to the manufacturer’s protocol (NEB, E2621S). After *E. coli* transformation and DNA maxi preparation (GenElute HP Plasmid Maxiprep Kit Endotoxin-Free (Sigma, NA0410)), positive clones for pcDNA3.1+5xTGFBR1-TTS and pcDNA3.1+5xEPHA2-TTS were verified by Sanger-seq.

The IDAP assay to pulldown proteins associated with RNA-DNA triplexes was performed similarly to ^37^. 6x10^6^ HEK-293 cells per sample were used to prepare the nuclear protein extract. Cells were pelleted, lysed in CM-lysis buffer (10 mM HEPES, 10 mM KCl, 1.5 mM MgCl2, 0.3 M sucrose, 0.1 mM EDTA, 1 mM DTT + protease inhibitors) and incubated on ice with 10% NP-40. The cells were subsequently overlaid onto SG buffer (10 mM HEPES, 10 mM KCl, 1.5 mM MgCl2, 1.5 M sucrose, 0.1 mM EDTA, 1 mM DTT + protease inhibitors) and centrifuged. The pellet was resuspended in NW buffer (10 mM HEPES, 10 mM KCl, 1.5 mM MgCl2, 0.1 mM EDTA, 1 mM DTT + protease inhibitors) and incubated for 1 h at 4°C in extraction buffer (20 mM HEPES, 1.5 mM MgCl2, 0.42 M NaCl, 0.2 mM EDTA, 25% glycerol, 1 mM DTT + protease inhibitors). After collecting the supernatant, the nuclear extract was incubated with streptavidin beads (Invitrogen, Dynabeads™ MyOne™ Streptavidin C1) for pre-clearance.

The triplex-forming oligonucleotides (TFOs) required for the assay (ordered as RNA oligo from IDT; for MEG3-TFR: 5’-rCrG +GrA+G rA+GrC +ArG+A rG+ArG +GrG+A rG+CrG-3’; for HIF1α-AS1-TTS: 5’-rGrC +GrG+C rG+GrA +GrG+A rA+ArG +ArG+A rA+ArG +GrArG-3’; Neg. CTL: 5’-rU+A rU+CrA +CrG+C rU+CrG rU+CrG rUrU+C rG+GrU +ArUrG-3’) with psoralen labeling (5PsorC6) at the 5’ end and desthiobiotin labeling at the 3’ end (3deSBioTEG) were custom made. Between the TFR and the desthiobiotin label, three iSp18 spacers (internal spacer 18) were included. TFOs were incubated for 18 h with 10x TF2 buffer (100 mM Tris-HCl pH 7.5, 700 mM NaCl, 0.02% NP-40), 10 mM MgCl2, H_2_O and 6000 ng of pcDNA3.1+ plasmid containing 5x the triplex target sites (TTS) of interest (pcDNA3.1+5xTGFBR1-TTS and pcDNA3.1+5xEPHA2-TTS, cloning as described above). After overnight incubation, the TFO-plasmid mix was UVA crosslinked at 365 nm on ice using the Spectrolinker XL-1000 UV Crosslinker (energy: 5000 µJ/cm2 (x100), waiting for 5 min, then again 5000 µJ/cm2 (x100)). The TFO-plasmid mixture was incubated with the streptavidin Dynabeads™ for 30 min, which were first washed with NCL-250 buffer (40 mM Tris-HCl pH 7.5, 4% glycerol, 8 mM DTT, 4 mM MgCl2, 0.5 mM EDTA, 250 mM NaCl) and then with NCL-50 buffer (40 mM Tris-HCl pH 7.5, 4% glycerol, 8 mM DTT, 4 mM MgCl2, 0.5 mM EDTA, 50 mM NaCl). Subsequently, the streptavidin beads were resuspended in 2xPM2 buffer (40 mM Tris-HCl pH 7.5, 8% glycerol, 16 mM DTT, 8 mM MgCl2, 5 mM ATP, 0.04% NP-40) and the previously prepared protein nuclear extract. After incubation for 2 h, beads were washed three times with NCL-250 buffer, followed by washing with a 20 mM Tris-HCl solution.

The pre-processed MS data from each of the six IDAP experiments was taken and the respective iBAQ values were combined into a data table. The values for the canonical triplex were statistically compared with the TFO alone, mismatched TTS and mismatched TFO, respectively, using limma (v3.66.0) ^45^. Significantly enriched (FDR < 0.1) proteins could subsequently be compared between the three contrasts.

### LC/MS workflow and analysis

For the sample preparation, the beads were supplemented with 6 M GdmCl, 50 mM Tris-HCl. Samples were supplemented with 10 mM TCEP and incubated at 95°C for 5 min. Reduced thiols were alkylated with 40 mM chloroacetamide and samples were diluted with 25 mM Tris-HCl, pH 8.5, 10% acetonitrile to give a final GdmCl concentration of 0.6 M. Proteins were digested with 1 µg trypsin (sequencing grade, Promega) overnight at 37 °C with gentle shaking. Digestion was stopped by the addition of trifluoroacetic acid to a final concentration of 0.5%. The peptides were then loaded onto a multi-stop-and-go tip (StageTip) containing three C18 discs and three SCX discs. Peptide purification and elution were performed as described ^50^. Peptides were eluted into wells of microtiter plates, dried and dissolved in 1% acetonitrile, 0.1% formic acid.

Liquid chromatography/mass spectrometry (LC/MS) was performed on a Thermo Scientific™ Q Exactive Plus equipped with an ultra-high performance liquid chromatography unit (Thermo Scientific Dionex Ultimate 3000) and a Nanospray Flex ion source (Thermo Scientific). Peptides were loaded onto a C18 reversed-phase precolumn (Thermo Scientific) followed by separation on a Picotip emitter tip (diameter 100 µm, 15 cm from MSWil) packed in-house with 1.9 µm Reprosil C18 resin (Dr. Maisch GmbH) using a gradient of 4% acetonitrile, 0.1% formic acid to 25% eluent B (99% acetonitrile, 0.1% formic acid) for 60 min, followed by additional gradients of 25% to 50% for 15 min and 50% to 99% for 1 min. The column was washed with 99% acetonitrile for 5 min and then with 4% acetonitrile, 0.1% formic acid for 13 min. All flow rates were set at 300 nl/min.

MS data were recorded using data-dependent acquisition. The full MS scan range was 300 to 2000 m/z with a resolution of 70000 and an automatic gain control (AGC) value of 3E6 total ion counts with a maximum ion injection time of 65 ms. Only charged ions >2 and <8 were selected for MS/MS scans with a resolution of 17500, an isolation window of 2 m/z and an AGC value of 1E5 ions with a maximum ion injection time of 65 ms. MS1 data were acquired in profile mode.

MaxQuant 2.0.3.0 ^51^ and Excel (Microsoft Office 2021) were used for data analysis. N-terminal acetylation (+42.01) and oxidation of methionine (+15.99) were selected as variable modifications and carbamidomethylation (+57.02) on cysteines as fixed modification. The human reference proteome database (UniProt ^52^, February 2024 (104539 entries, canonical & isoforms)) was used to identify peptides and proteins with a false discovery rate (FDR) of less than 1%. The ’match between runs’ option was enabled within 1 min of the retention time.

In Perseus ^53^, the data (LFQ values, label-free quantification) were filtered based on categoricals, including the options identified by site only, reverse sequencing and potential contaminants. The data were then transformed to log2(x) and the normal distribution of the data was calculated. Filtering of the data was continued by selecting only proteins identified multiple times in each group and based on valid values. Missing values were imputed by replacing them with the smallest available value in the matrix. For follow-up analysis, the iBAQ values of the respective experiments were included. The Perseus workflow was used for all MS-based experiments.

### MS-mapping UV-sensitive HMGB2 peptides

Human umbilical vein endothelial cells (HUVECs; one batch, 3 × 10⁶ cells per sample) were left untreated or UV-irradiated (254 nm). Three independent experiments per condition were performed. Cells were scraped into Hanks’ balanced salt solution, pelleted and resuspended in buffer A (10 mM HEPES, pH 7.9, 10 mM KCl, 0.1 mM EDTA, 0.1 mM EGTA). After 15 min on ice, NP-40 was added and nuclei were pelleted by centrifugation. Nuclear proteins were extracted for 15 min at 4 °C in buffer C (20 mM HEPES, pH 7.9, 150 mM NaCl, 2.5 mM MgCl₂, 0.5 mM CaCl₂, 1% NP-40) containing 0.1 mM DTT, PMSF and protease inhibitors. HMGB2 was immunoprecipitated from the nuclear extract with a rabbit anti-HMGB2 antibody (Abcam, ab67282). Beads were washed three times with buffer C containing 0.1% NP-40 without inhibitors and twice with 50 mM Tris-HCl, pH 7.5, 150 mM NaCl, transferred to fresh tubes and stored at −20 °C.

Bead-bound proteins were denatured in 6 M guanidine hydrochloride, 50 mM Tris-HCl, reduced with 10 mM TCEP (5 min, 95 °C) and alkylated with 40 mM chloroacetamide. After dilution to 0.6 M guanidine hydrochloride with 50 mM ammonium bicarbonate, proteins were digested overnight at 37°C with 1 µg trypsin (sequencing grade, Promega), and digestion was stopped with 0.5% trifluoroacetic acid. Peptides were desalted and fractionated on StageTips containing three C18 and three SCX disks ^50^, and three peptide fractions per sample (C, D and E) were loaded onto Evotips.

Peptides were separated on an Evosep Eno system (Evosep) with the 30 samples-per-day method on an Evosep Performance C18 column (15 cm × 150 µm, 1.5 µm particle size, 40 °C) and analyzed on a timsTOF HT mass spectrometer (Bruker). Data were acquired in dia-PASEF mode with a TIMS mobility range of 0.60–1.60 V·s·cm⁻², an *m/z* acquisition range of 100–1700 and an accumulation/ramp time of 100 ms. The dia-PASEF scheme comprised 24 isolation windows of 25 m/z covering m/z 400–1000, acquired in ten PASEF ramps per cycle (1.17 s). Collision energy was increased linearly from 20 to 59 eV across the mobility range. Each sample was analyzed in technical duplicate, each with three peptide fractions, giving 36 LC–MS/MS runs.

Raw data were processed with Spectronaut (v21.0.260602.94842, Biognosys) using the directDIA+ (Deep) workflow and the human UniProt reference proteome including isoforms (UP000005640, March 12, 2026; 105,657 entries). Settings were Trypsin/P with up to two missed cleavages, carbamidomethylation of cysteine as fixed modification, and methionine oxidation and protein N-terminal acetylation as variable modifications. Precursor Q-value cut-offs were 1% at run and experiment level, protein group Q-value cut-offs 5% (run) and 1% (experiment).

Quantification was based on MS2 peak areas with automatic cross-run normalization and interference correction, without missing-value imputation. Peptide and protein group quantities were calculated as the mean of up to three precursors per stripped peptide sequence and up to three peptides per protein group, respectively.

Protein-normalized, sequence-resolved peptide mapping analysis follows the rationale of RBR-ID ^54^: peptides that are UV-crosslinked to RNA carry nucleotide adducts, no longer match their unmodified mass and are lost from the quantified signal. RNA-contacting regions are therefore expected to show lower peptide recovery after UV irradiation relative to the protein as a whole.

For each duplicate analysis, peptide (PEP.Quantity) and protein group (PG.Quantity) quantities exported from Spectronaut were summed over fractions C, D and E. Missing peptide values were not imputed; only fractions with a value were summed. Summed peptide quantities were divided by the summed HMGB2 protein group quantity of the same duplicate. Normalized values of the two duplicates were averaged for each experiment (n=3 per condition), and log₂ fold changes were calculated from the mean normalized quantities of UV-treated versus untreated samples. No statistical test was applied. SD and n are given in Sup. Table S12. Claude (Opus 5.5, Anthropic) was used to independently verify all calculations.

The 33 distinct peptide sequences were mapped to the canonical human HMGB2 sequence (UniProt P26583, 209 amino acids), and each peptide was plotted as a horizontal line spanning its sequence position. HMG box A (residues 9-79) and HMG box B (residues 95-163) were annotated according to UniProt ^55,56^. HMGB1 (UniProt P09429) co-purification was estimated as the ratio of the integrated HMGB1 and HMGB2 protein group quantities in each duplicate. Negative log₂ fold changes indicate lower peptide recovery relative to HMGB2 after UV irradiation.

### Electrophoretic mobility shift assay (EMSA)

DNA:DNA:RNA triplex samples were analyzed with EMSA using native PAGE. Gels were prepared using 12.5% (v/v) polyacrylamide and TBE buffer (10 mM TBE, 25 mM sodium chloride, 10 mM magnesium chloride, pH 7.5) or HEPES buffer (25mM HEPES/NaOH, 50 mM sodium chloride, 10 mM magnesium acetate, pH 7.4). Both ssDNA and dsDNA samples were annealed for 5 min at 95°C and cooled to room temperature in the Thermomixer to ensure proper hybridization. RNA samples were heated to 70°C for 5 min and then kept on ice until use. Before loading samples, gels were prerun at a constant voltage (80V) for 30 min. After this, bands were separated at constant voltage (80V) for up to 3h. Detection of bands was performed directly with the LICOR ODYSSEY CLx scanning system in the case of labeled nucleotides (IRDye or Tye dyes) or after staining with SYBR™ Gold Nucleic Acid Gel Stain (Invitrogen) for 30 min with the Intas Gel stick scanning system.

For RNA:Protein samples, 5% (v/v) polyacrylamide gels were prepared with HEPES buffer (25mM HEPES/NaOH, 50 mM sodium chloride, 10 mM magnesium acetate, pH 7.4). Before loading samples, gels were prerun at a constant voltage (80V) for 30 min. After this, bands were separated at 80V for 45 min followed by 100V for 30 min. Gels were stained with SYBR™ Gold Nucleic Acid Gel Stain (Invitrogen) for 30 min and detected with the Intas Gel stick scanning system. For supershift assays, 1.3 µg of HMGB2 antibody (Abcam) were added to the reaction mix.

The following DNA sequences (IDT) were used for triplex target sites: *TGFBR1* 5’-5IRD800CWN-ACA AGA GAG CAA GAG AGA AAG AGA GAG AGG GAG AGA GAG AGA GAG AGG GAG GAG AGC TTA-3’ for fluorescent EMSA, *TGFBR1*-TTS 36mer hairpin ssDNA 5’-AGA GAG AGG GAG AGA GTT TTC TCT CTC CCT CTC TCT-3’ and *TGFBR1*-TTS 28mer dsDNA 5’-AGA AAG AGA GAG AGG GAG AGA GAG AGA G-3’ for EMSAs that were stained subsequently with SYBR gold.

The following RNA sequences (IDT) were used for triplex forming oligonucleotides: *MEG3* 5’-IRD800CWN-CGG AGA GCA GAG AGG GAG CG-3’ and *MEG3* 5’-5TYE705-CGG AGA GCA GAG AGG GAG CG-3’ for fluorescent EMSA, *MEG3* 5’-CGG AGA GCA GAG AGG GAG CG-3’ for EMSAs that were stained subsequently with SYBR gold.

### Microscale Thermophoresis

For MST measurement using HMGB2 as the fluorescent target, HMGB2 (self-purified, see below, containing aa 1-186) was labeled with the Monolith Protein Labeling Kit RED-NHS 2nd Generation (NanoTemper) according to the manufacturer’s specifications. Degree of labeling was assessed. A serial dilution with the ligands of interest was prepared (1:1 dilution of buffer and ligand), followed by an incubation with a constant concentration of fluorescently labeled HMGB2 protein. The incubation mixes were loaded into Monolith Premium Capillaries (M0-K025) and MST was performed on the Monolith NT.115 (MST power medium, excitation power 48-56%). MST measurement using Cy5-*MEG3* as the fluorescent target was executed by preparing a serial dilution as described above and adding a constant concentration of ligand of interest (*TGFBR1* DNA or HMGB2 mutant proteins or a combination of both). Mixtures were loaded into Monolith NT.115 Series capillaries. To assess binding of mutant HMGB2 protein to the *MEG3*-*TGFBR1* Triplex, the concentration that yielded approx. 50% binding saturation of *TGFBR1* DNA titrated to *MEG3* was set as the concentrations used in the triple binding assay. HMGB2 mutant proteins were titrated against the *MEG3*-*TGFBR1* mixture and mixes were incubated for 30 min before loading into Monolith NT.115 Series capillaries and detection. Raw MST data were analyzed with the MO.Affinity Analysis 3 (x86) software provided by Nanotemper. Normalized change in ratio (Δ_Fnorm_) of fit values was plotted against ligand concentration.

The following DNA sequences (IDT) were used for triplex target sites: *TGFBR1* 5’-AGA GAG AGG GAG AGA GTT TTC TCT CTC CCT CTC TCT-3’. The following RNA sequences (IDT) were used for triplex forming oligonucleotides: *MEG3* 5’-CGG AGA GCA GAG AGG GAG CG-3’ for MST measurements with the fluorescent HMGB2 protein and 5’-Cy5-CGG AGA GCA GAG AGG GAG CG-3’ for MST measurements with *MEG3* as the fluorescent target.

### Proximity ligation assay

To assess RNA:DNA, RNA:protein and DNA:protein proximity *in vitro*, a proximity ligation assay (PLA) was performed. Overexpressed cells with the plasmid of interest were seeded into 8-well ibidi slides. On the next day, cells were washed with DPBS (Gibco) and fixed with 4% PFA (Roth) in PBS at room temperature. The reaction was quenched using 2% Glycine, followed by permeabilization of cells in 0.5% Triton in PBS supplied with SUPERase (Invitrogen) on ice. Afterwards, cells were washed with 0.1 M Triethanolamine plus increasing concentrations of glacial acetic acid. After washing with PBS+Tween, hybridization buffer was added and antisense probes for nucleic acids of interest were prepared for adding to the samples. Antisense probes were incubated with the cells overnight at 60°C. Next, stringent washes were performed with gradually decreasing concentrations of deionized formamide in SSC (Gibco). Cells were washed with Maleic buffer + Tween twice. Subsequently, cells were blocked twice with Duolink blocking reagent (Sigma-Aldrich) and primary antibodies against the protein or tag of interest were diluted and added to the slides. The Duolink PLA protocol was followed as indicated by the manufacturer (Sigma-Aldrich). Duolink In Situ Detection Reagents Orange (Merck/Sigma-Aldrich, DUO92007) was used together with the following Duolink reagents (PLA probes): Duolink In Situ PLA Probe Anti-Mouse MINUS (Merck/Sigma-Aldrich, DUO92004), Duolink In Situ PLA Probe Anti-Rabbit PLUS (Merck/Sigma-Aldrich, DUO92002) and Duolink In Situ PLA Probe Anti-Goat PLUS (Merck/Sigma-Aldrich, DUO92003).

The following sequences have been used for the rISH-PLA: Biotinylated *MEG3*-TFR 5’-5BiosG/GGA TCC TCT CGT GGG CGC-3’ (Qiagen), Digoxigenin-tagged *TGFBR1*-TTS 5’-5DigN/CTC TCC TCC CTC TCT CTC TCT CTC TCC CTC TCT CTC TTT CTC TCT TGC TC-3’ (IDT) and 5’-5DigN/CTG GCT CGG CCA CAA TCA AAG ACC CTA TTT TTC TGA ATT ACA GAA GAG CA-3’ (IDT).

### RNA and DNA Hybridization

RNA and DNA hybridization was performed as described elsewhere^57^ with slight modifications. Approx. 10^5 HUVECs were seeded into 8-well ibidi slides. On the next day, cells were fixed with 4% Paraformaldehyde in PBS for 15 min at room temperature. Cells were washed twice with 1x PBS followed by a wash with 2x Saline Sodium Citrate (SSC, Invitrogen). Denaturation solution (70% deionized Formamide, 2x SSC) was prepared and added to the cells. The ibidi slide was kept at 80°C for 15 min. Meanwhile, respective DNA FISH probes were diluted in hybridization buffer (10% dextran sulfate, 2 mM Vanadyl ribonucleoside complex, 1 µl SUPERase, 0.02% RNase-free BSA, 400 µg *E.coli* tRNA, 50% formamide, 2xSSC) and heated at 80°C for 3 minutes. The cells were briefly washed in FISH buffer (50% Formamide, 2x SSC) and DNA probes were added to them. Cells were kept at 37°C for 24 h inside a humidified chamber. On the next day, cells were washed twice with FISH buffer for 10 min each at 37°C and then briefly washed with RNA FISH buffer (10% Formamide, 2x SSC) twice. RNA FISH probes were prepared in Hybridization buffer (Stellaris) supplemented with 100% deionized Formamide, and added onto the cells. Cells were incubated at 37°C for 16 h inside a humidified chamber. After this, cells were washed twice with RNA FISH buffer for 15 min at 37°C. DAPI was added to the second wash in a 1:200 dilution. Subsequently, cells were washed twice with 2x SSC. For longer storage times, cells were kept in PBS+ 0.02% sodium azide. Cells were imaged with LSM 800 (Zeiss, 40x objective).

The following sequences have been used for hybridization: TYE665-tagged *MEG3*-TFR 5’-5TYE665/GGA TCC TCT CGT GGG CGC-3’ (Qiagen), 6FAM-tagged *TGFBR1*-TTS 5’-6-FAM/CTC TCC TCC CTC TCT CTC TCT CTC TCC CTC TCT CTC TTT CTC TCT TGC TC-3’ (IDT) and 5’-6-FAM/CTG GCT CGG CCA CAA TCA AAG ACC CTA TTT TTC TGA ATT ACA GAA GAG CA-3’ (IDT).

### Sample preparations of nucleic acids for CD and NMR Spectroscopy

All oligomeric nucleic acids (*TGFBR1*-TTS and *MEG3*-TFR) were ordered from GE Healthcare Dharmacon (**Table 2**). All samples were purified via HPLC in house. All nucleic acids were desalted using spin concentration devices. Final sample concentrations were determined by a NanoDrop device.

**Table 2.**
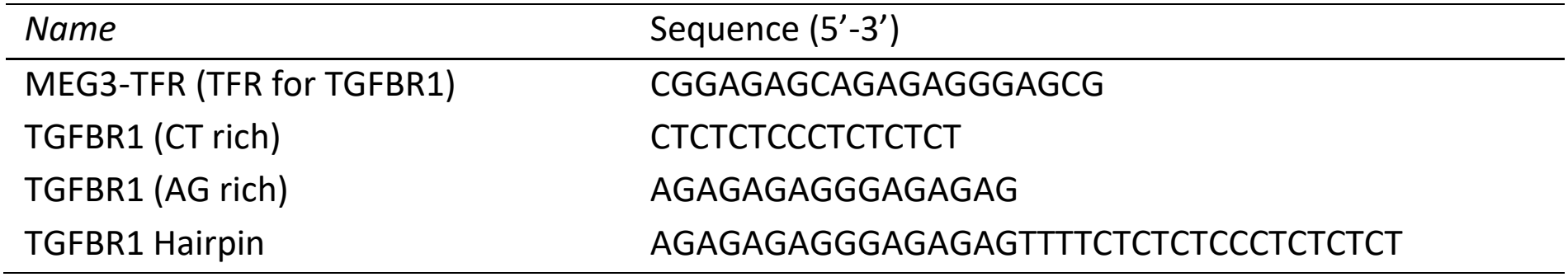
Sequences of oligonucleotides used for CD spectroscopy and thermal melting assays.

### Circular Dichroism Spectroscopy and thermal melting assays

Spectra and melting assays were recorded on a Jasco J-810 spectropolarimeter. A 1 mm light path quartz cell was used, with a sample volume of 220 µl. 1 eq of sample concentration corresponds to 8 µM, in 25 mM HEPES, 50 mM NaCl, 10 mM MgCl2 at pH 7.4 (antiparallel triplex buffer). Spectra were recorded with 8 accumulations, followed by a Savitzky-Golay filter^58^ with a window function of 25 and a polynomial order of two. Recorded ellipticity in millidegrees (mdeg) was converted into molar ellipticity [θ]=deg×cm2×mol-1. Melting assays were acquired with point measurements of a single wavelength (maxima) from 5-95°C at a temperature rate of 1°C/min. Evaluation of the assay was achieved by plotting and normalizing the recorded points, following smoothing with various window functions and polynomial order of two Savitzky-Golay filter^58^ was carried out. The smoothed function was derived to yield minima as melting points (Tm).

### Bacterial expression and purification of recombinant proteins

*E. coli* BL21(λDE3) carrying the expression plasmids pE-6xHis-SUMO-HMGB2-1-186aa, pE-6xHis-SUMO-HMGB2-1-186aa-ΔHMG-box1 and pE-6xHis-SUMO-HMGB2-1-186aa-ΔHMG-box2 (from Genescript) (**Table 3**) were grown at 36°C and 120 rpm, until they reached an OD600 of 0.6-0.7. Induction was performed with 1 mM of isopropyl-beta-D-thiogalactopyranoside (IPTG) followed by overnight growth at 18°C and 120 rpm. The cells were harvested at 4,000 rpm for 45 min at 4°C. Resuspension was carried out in buffer A (50 mM NaH_2_PO_4_, 300 mM NaCl, 20 mM Imidazole, 1 mM 2-Mercaptoethanol pH 7.8). Lysis was done with a microfluidizer (M-110P) for 10 min at 1000 bar. The lysate was cleared via centrifugation at 18,000 rpm for 45 min at 4°C. The supernatant was loaded onto a Ni^2+^ Sepharose (HisTrap™) column from Cytiva. Non-binding proteins were flushed down with buffer A, weakly nonspecifically bound proteins were washed off using 4% of buffer B (50 mM NaH_2_PO_4_, 300 mM NaCl, 400 mM Imidazole, 1 mM 2-Mercaptoethanol pH 7.8). Specifically bound proteins were eluted over a 20 min gradient (4-100%) of buffer B. Fractions containing the protein of interest were merged and dialyzed overnight against 4 L of buffer A, and Ulp1 peptidase (purified in house) was added to cleave the 6x-His-SUMO tag. The cleaved protein was reapplied onto the Ni^2+^ Sepharose column (HisTrap 5 mL, Cytiva), this time eluting in the flow-through. Fractions were merged and loaded onto a SEC column (Superdex pg 200 HiLoad from Cytiva), elution buffer contained 50 mM NaH_2_PO_4_, 300 mM NaCl, 1 mM TCEP. The purified protein was rebuffered in the appropriate buffers used in the experiments. Protein fractions and final products of the purification were analyzed with SDS-PAGE and Coomassie staining.

**Table 3.** Recombinant HMGB2 constructs used for biophysical characterization.

| HMGB2 construct name | Translated HMGB2 sequence (N→C) without 6x-His and SUMO tag |
|---|---|
| pE-6xHis-SUMO-HMGB2-1-186 aa (residues 1-186, lacking the acidic tail at residues 187-209) | MGKGDPNKPRGKMSSYAFFVQTCREEHKKKHPDSSVNFAEFSKKCSERWKTMSAKEKSKFEDMAKSDKARYDREMKNYVPPKGDKKGKKKDPNAPKRPPSAFFLFCSEHRPKIKSEHPGLSIGDTAKKLGEMWSEQSAKDKQPYEQKAAKLKEKYEKDIAAYRAKGKSEAGKKGPGRPTGSKKKNEP |
| pE-6xHis-SUMO-HMGB2-1-186aa-ΔHMG-box1 | MGKGDPNKPPKGDKKGKKKDPNAPKRPPSAFFLFCSEHRPKIKSEHPGLSIGDTAKKLGEMWSEQSAKDKQPYEQKAAKLKEKYEKDIAAYRAKGKSEAGKKGPGRPTGSKKKNEP |
| pE-6xHis-SUMO-HMGB2-1-186aa-ΔHMG-box2 | MGKGDPNKPRGKMSSYAFFVQTCREEHKKKHPDSSVNFAEFSKKCSERWKTMSAKEKSKFEDMAKSDKARYDREMKNYVPPKGDKKGKKKDPNAAKGKSEAGKKGPGRPTGSKKKNEP |

### Nuclear Magnetic Resonance Spectroscopy

All samples were prepared in buffer containing 20 mM NaPi, 1 mM TCEP with 5% D_2_O at pH 6.7. Referencing was achieved with 2,2-dimethyl-2-silapentane-5-sulfonate (DSS). Sample concentrations ranging from 100 µM to 0.540 mM were used. Water suppression was achieved by employing excitation sculpting ^59^ or jump-return ^60^ pulse sequences. The spectra were recorded on 900 MHz and 950 MHz NMR spectrometers from Bruker with either AVIIIHD or AV NEO consoles. The spectrometers were equipped with cryogenic triple resonance probes and a z-axis pulsed-field gradient accessory. 900 MHz Cryo TCI ^1^H [^13^C, ^15^N], 950 MHz Cryo TCI ^1^H [^13^C, ^15^N]. To characterize the folding of HMGB2 protein and its deletion mutants, we recorded the BEST-TROSY experiments at 298 K ^61^. Data processing and plotting was carried out in TopSpin 4.5.0.

### Histone and mononucleosome binding assay

For the histone and mononucleosome *in vitro* complex formations, 1 µg of plasmid pcDNA3.1+5xTGFBR1-TTS containing five times the *TGFBR1*-TTS (which is the target site of the *MEG3*-TFR) was incubated for 20 min at 37°C with 125 pmol *MEG3*-TFR oligonucleotide and/or 500 ng full-length recombinant HMGB2 (Abcam, AB109962), with or without 1 µg recombinant Histone Octamer H3.1 (Active Motif, 31470) or 1 µg recombinant Mononucleosome H3.3 (Active Motif, 81071). TriTrack DNA Loading Dye (Thermo Fisher) was added and equal amounts were loaded onto a 1 % agarose gel and run for 50 min at 120 V and 4°C.

### Ligase-mediated DNA circularization assay

For all ligation reactions, a 307 bp fragment of pcDNA3.1+5xTGFBR1-TTS containing only the 5x*TGFBR1*-TTS was used. This fragment was generated with compatible (“complementary”) sticky ends that can be ligated together to allow self-ligation and ligation to higher-order products. To generate the fragment, 100 μg of pcDNA3.1+5xTGFBR1-TTS was digested with *BglII* (Thermo Fisher, FD0083) and *BamHI* (Thermo Fisher, FD0054) in fast digest buffer (Thermo Fisher) for 2 h at 37°C and gel-purified.

Ligation of the 307 bp *TGFBR1*-TTS fragment was performed in T4 DNA Ligase Buffer (Thermo Fisher, EL0011) with or without 500 pmol of *MEG3*-TFR oligonucleotide (same as used for EMSA), 500 pmol of *PARTICLE*-TFR, 500 ng full-length recombinant HMGB2 (Abcam, AB109962) and RNase A (Thermo Fisher, DNase and protease-free, EN0531), which were pre-incubated for 20 min. 5 U T4 ligase (Thermo Fisher, EL0011) were added and incubated for 1 h at RT. The ligation was stopped and the products were purified. The products were amplified using qPCR with 1 ng purified fragment, 5 pmol of each primer (forward 5’-GGA GAG AGG GAT CTC CCG AT-3’, which binds to the ligated connection, reverse 5’-CTC TCT CTC CCT CTC TCT CT-3’) and 10 μl iTaq Universal SYBR green supermix (Biorad, 1725125). PCR conditions were the following: initial melting at 95°C (3:15 min), 35 cycles of denaturation at 95°C for 15 sec, annealing at 55°C for 20 sec and hybridization at 72°C for 20 sec. Afterwards, TriTrack DNA Loading Dye (Thermo Fisher) was added and the samples were loaded onto a 1 % agarose gel.

### DNA accessibility assay with DNase I

For the DNA accessibility assay with DNase I, 1 μg pcDNA3.1+5xTGFBR1-TTS plasmid DNA containing five times the *TGFBR1*-TTS was incubated with or without 1 μg recombinant Histone Octamer H3.1 (Active Motif, 31470), 125 pmol *MEG3*-TFR oligonucleotide and 500 ng full-length recombinant HMGB2 (Abcam, AB109962) in DNase I buffer (Thermo Fisher, RNase-free, EN0525). After 20 min at 37°C, 0.005 U DNase I (Thermo Fisher, RNase-free, EN0525) were added for 2 min at RT and the reaction was stopped. Proteins were digested with 50 μg/ml Proteinase K (Thermo Scientific, EO0491) for 15 min at 65°C. Afterwards, TriTrack DNA Loading Dye (Thermo Fisher) was added and the mixture was incubated for 15 min at 80°C. Equal amounts were loaded onto a 1 % agarose gel and run for 50 min at 120 V and 4°C.

### RNA-seq

RNA was isolated as described above. RNA and library preparation integrity were verified with LabChip Gx Touch (Perkin Elmer). RNA amounts were normalized and 500 ng of total RNA was used as input for Watchmaker RNA Library Prep Kit with Polaris™ Depletion following manufacturer’s protocol (Watchmaker Genomics). Sequencing was performed on the AVITI platform (Element Bio) using CloudbreakFS-High-150Cycles flowcell with 2x 76bp paired-end setup.

Fastp version 1.3.6 was employed to trim reads after a quality drop below a mean of Q15 in a window of 5 nucleotides and keeping only filtered reads longer than 15 nucleotides ^62^. Reads were aligned against Ensembl human genome version hg38 (Ensembl release 109) with STAR 2.7.11b ^63^. Alignments were filtered to remove duplicates with Picard 3.4.0 (Picard: A set of tools (in Java) for working with next generation sequencing data in the BAM format, “Picard Toolkit.” 2019. Broad Institute, GitHub Repository. https://broadinstitute.github.io/picard/; Broad Institute), multi-mapping, ribosomal, or mitochondrial reads. Gene counts were established with featureCounts 2.0.4 by aggregating reads overlapping exons on the correct strand excluding those overlapping multiple genes ^64^. The raw count matrix was normalized with DESeq2 version 1.48.2 ^65^. Contrasts were created with DESeq2 based on the raw count matrix. Genes were classified as significantly differentially expressed at average count > 5, multiple testing adjusted p-value < 0.05, and log2FC < -0.32 or log2FC > 0.32. The Ensembl annotation was enriched with UniProt data ^52^.

### Data availability

The proteomics and transcriptomics/genomics data supporting the findings of this study are available from the corresponding author upon reasonable request.

### Statistics

Unless otherwise indicated, data are given as means ± standard deviation (SD). Calculations were performed with Prism 10.5.0 or BiAS.10.12. The latter was also used to test for normal distribution and homogeneity of variance. In case of multiple testing, Tukey correction was applied. For multiple group comparisons ANOVA followed by post hoc testing was performed. Individual statistics of dependent samples were performed by paired t-test, of unpaired samples by unpaired t-test and if not normally distributed by Mann-Whitney test. P values <0.05 were considered significant. Unless otherwise indicated, n indicates the number of individual experiments.

## Acknowledgments

We thank Judit Izquierdo Ponce for excellent technical assistance and Jana Meisterknecht for help with mass spectrometry. We are grateful to Katalin Pálfi for help with cell culture, and Shaza Haydar for molecular cloning.

This work was supported by the Goethe University Frankfurt am Main, the DFG Excellence Cluster Cardiopulmonary Institute (CPI) EXC 2026, the DFG Transregio TRR267 (Project-ID 403584255 - TRR 267; TP A04 (to M.S.L.), TP A06 (to H.S. and R.P.B.), TP A09 (to G.D.) and TP Z02 (to I.W.)) and the DFG excellence cluster SCALE EXC 3094 (project no. 533751785, to G.D.). Work at BMRZ, an Instruct-ERIC centre for integrated structural biology, is supported by the state of Hesse.

## Author information

These first authors contributed equally: Marie E. Bayer, Maximilian Braun

## Author contributions

M.E.B., M.B., J.S., R.H., I.W., M.S.L., H.S. and R.P.B. designed the experiments. M.E.B., M.B., J.S., A.Y.K., S.G., K.S., J.A.O., A.B., P.T., L.E.K., R.H., I.W. and M.S.L. performed the experiments. M.E.B., M.B., J.S., T.W., S.G., K.S., J.A.O., A.B., P.T., K.M., A.C.-O., J.W.-B., R.H., I.W., M.S.L., H.S. and R.P.B. analyzed the data. T.W., S.G. and J.A.O. performed bioinformatics. G.D., G.L., H.B. and I.W. helped with research design and advice. M.E.B., T.W., M.S.L., H.S. and R.P.B. wrote the manuscript. All authors interpreted the data and approved the manuscript.

