## Supplementary Figures 1-6 for "HMGB2 stabilizes RNA-DNA triplexes and facilitates triplex-dependent gene expression control"

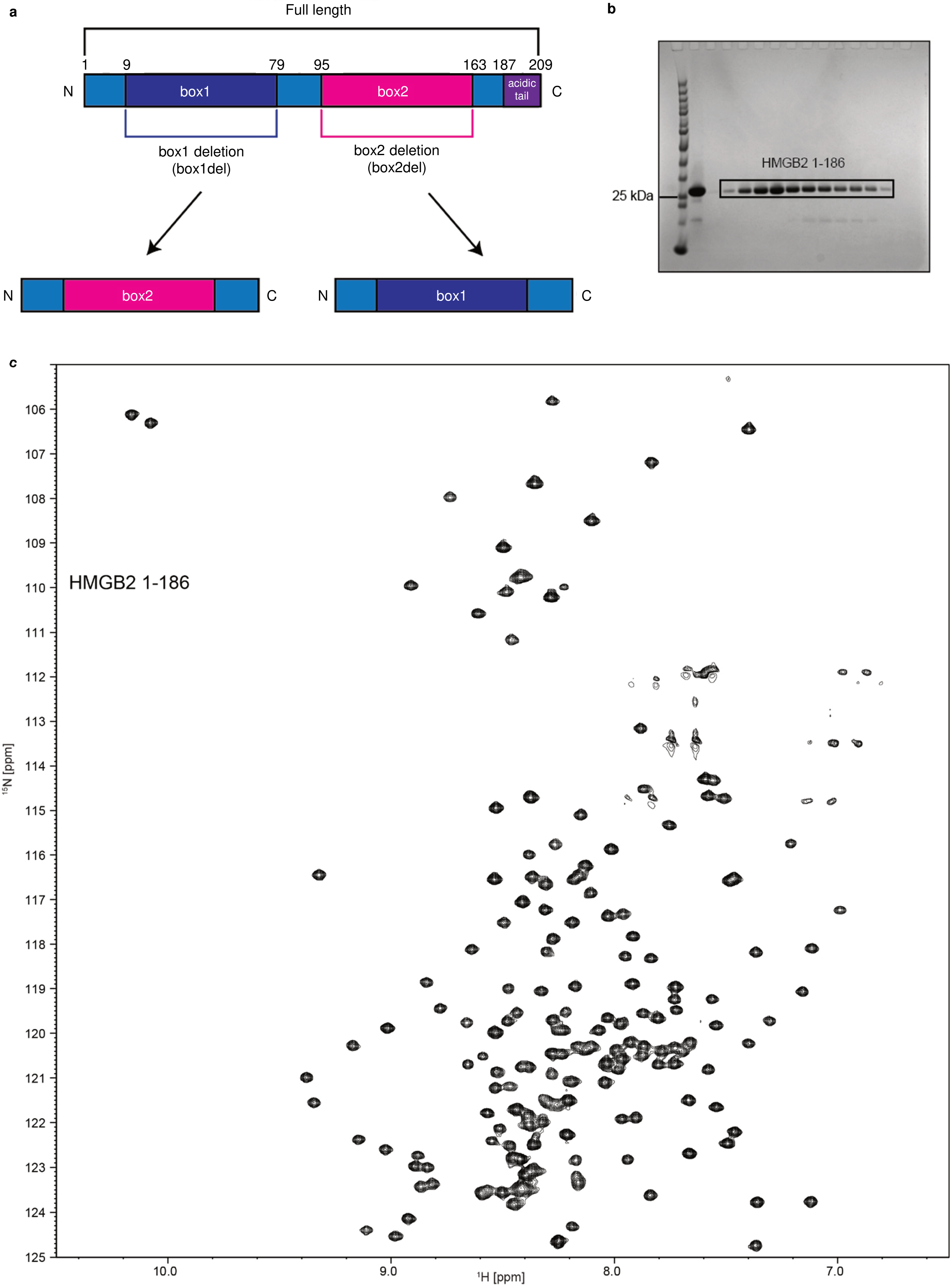


**Supplementary figure 1.**
**(a)** Schematic representation of HMGB2 constructs. **(b)** SDS-PAGE of all SEC fractions containing HMGB2 1-186 aa. **(c)** $^{1}H$-$^{15}N$ BEST-TROSY of HMGB2 1-186 aa. Sample concentration was 540 µM, buffer contained 20 mM NaPi, 1 mM TCEP with 5% $D_2O$ at pH 6.7 and measurement was done at 298 K.

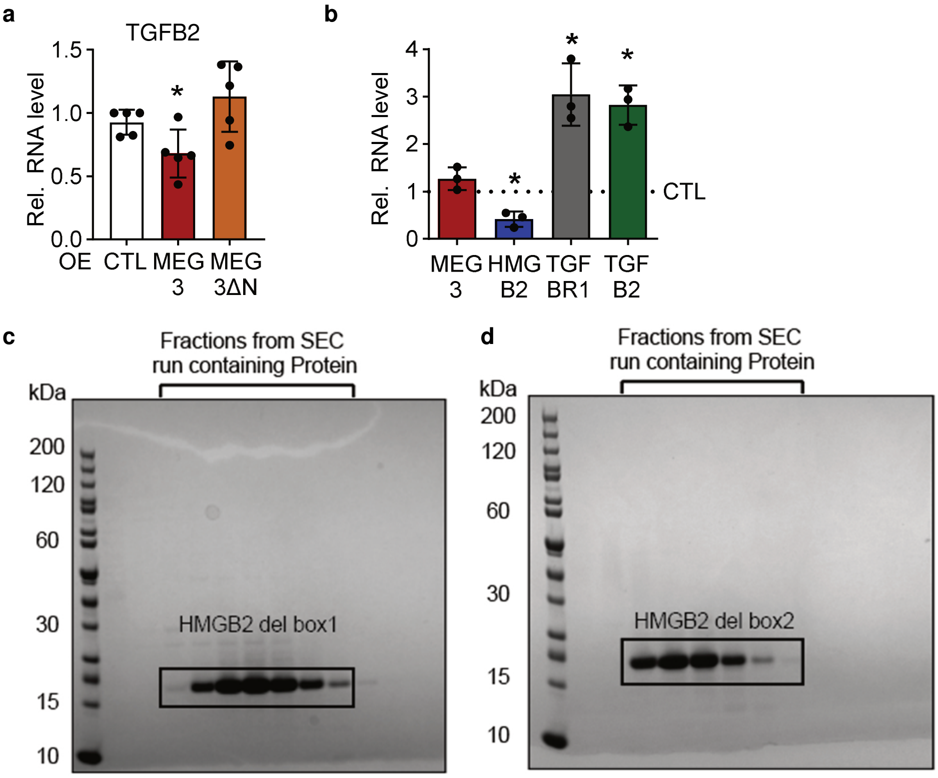


**Supplementary figure 2.**
**(a)** Relative RNA level of *TGFB2* by RT-qPCR 24 h after overexpression (OE) of full length *MEG3* (pCI-MEG3) or *MEG3* mutant with an N-terminal deletion (pCI-MEG3-del5, MEG3ΔN) in HUVEC for 24 h. An empty plasmid served as negative CTL. n=5, paired t test. **(b)** Relative RNA level of *MEG3*, *HMGB2*, *TGFBR1* and *TGFB2* by RT-qPCR after using an alternative siRNA against *HMGB2* (Thermo Fisher Scientific, HSS104855) in HUVEC. Scrambled siRNA served as negative control (CTL) and was set as 1 (dashed line). n=3; paired t-test. **(c)** SDS-PAGE of all SEC fractions containing HMGB2-ΔHMG-box1. **(d)** SDS-PAGE of all SEC fractions containing HMGB2-ΔHMG-box2. Error bars are defined as mean ± SD. $*p < 0.05$.

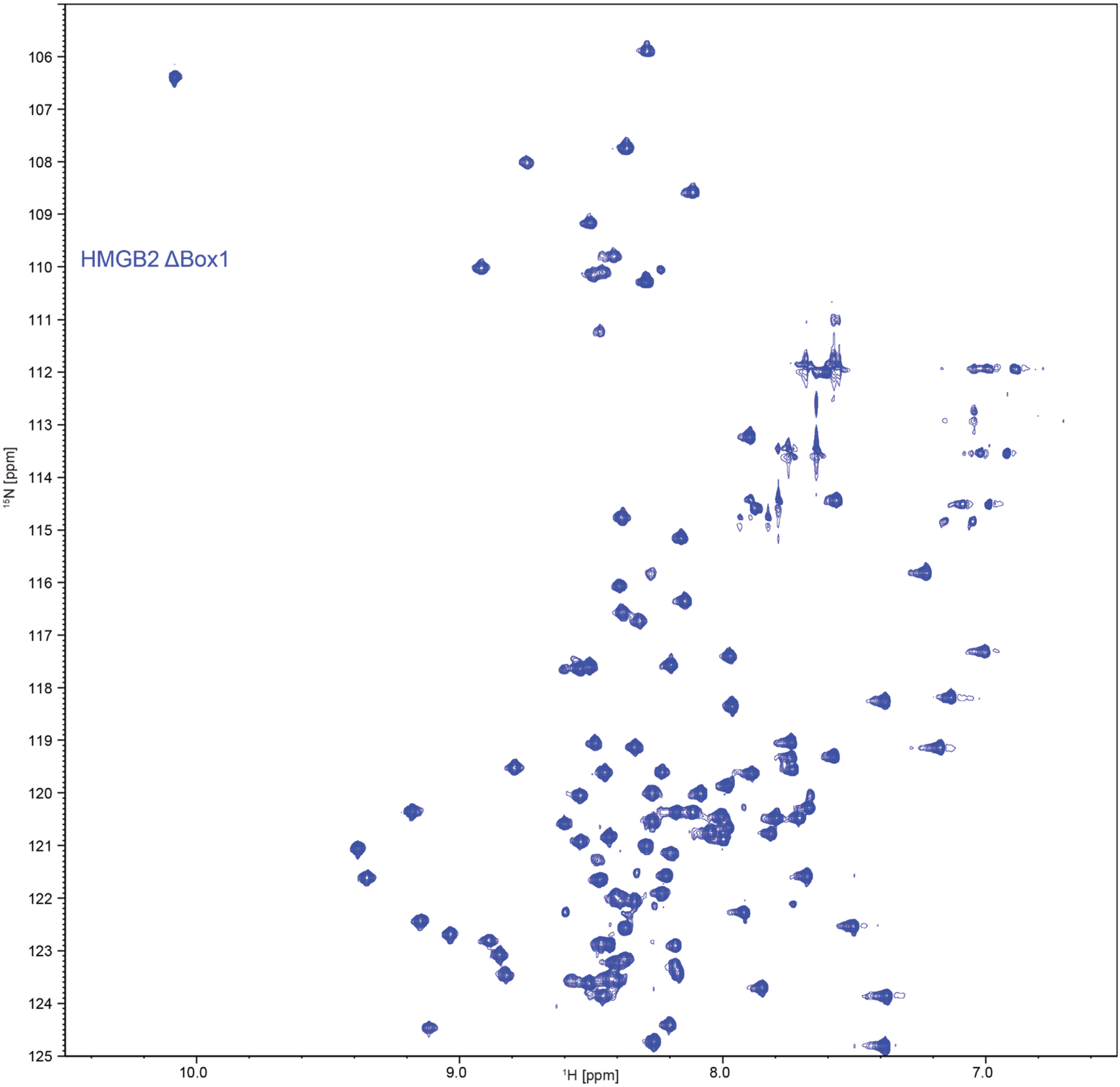


**Supplementary figure 3.**
$^{1}H$-$^{15}N$ BEST-TROSY of HMGB2 ΔHMG-box1. Sample concentration was 100 μM for HMGB2 ΔHMG-box1. Elution was done in a buffer containing 20 mM NaPi, 1 mM TCEP with 5% $D_2O$ at pH 6.7 and 298 K.

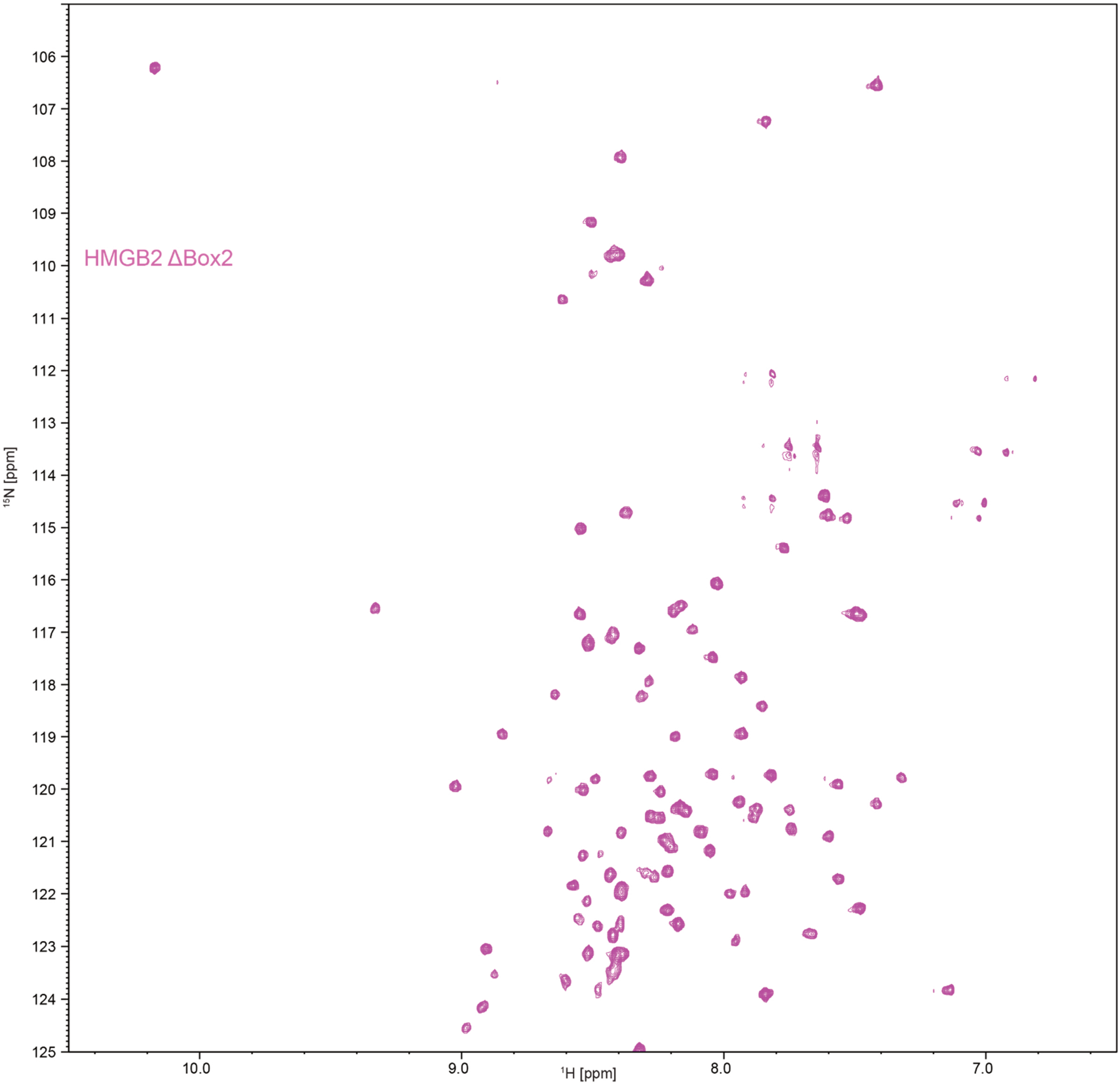



**Supplementary figure 4.**
$^{1}H$-$^{15}N$ BEST-TROSY of HMGB2 ΔHMG-box2. Sample concentration was 100 µM for HMGB2 ΔHMG-box2. Elution was done in a buffer containing 20 mM NaPi, 1 mM TCEP with 5% $D_2O$ at pH 6.7 and 298 K.

**a**

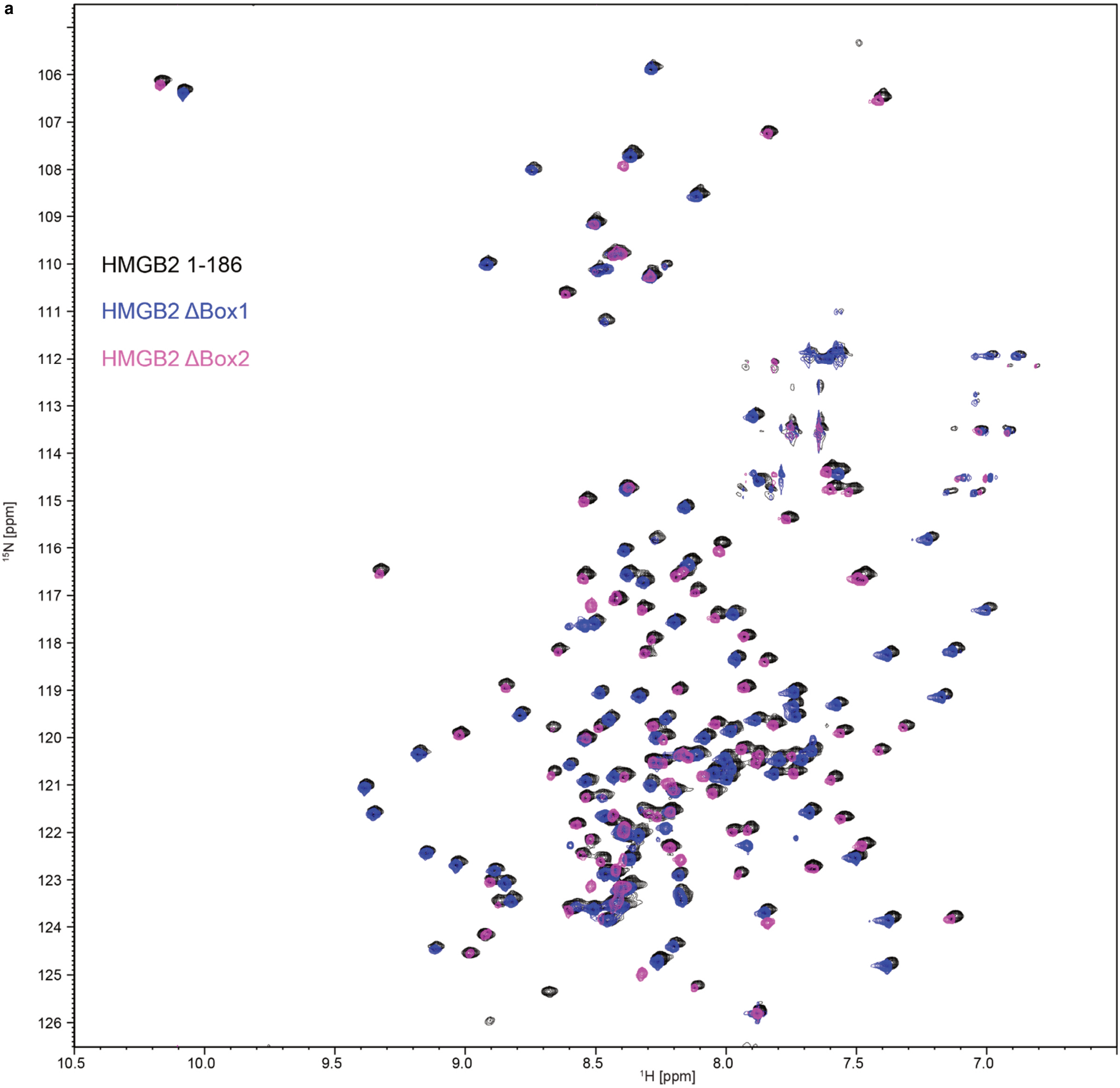


**b**

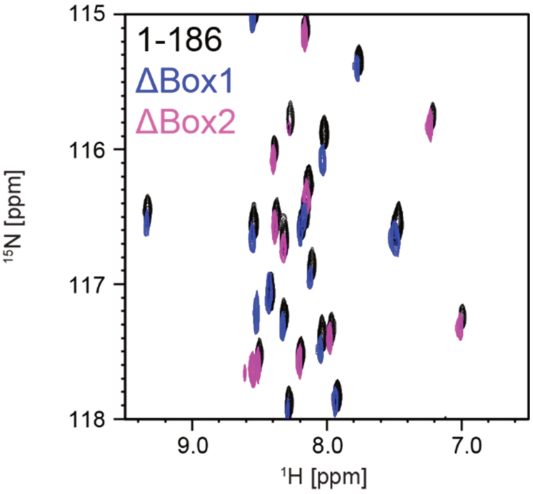


**Supplementary figure 5.**

**(a&b)** Overlay of $^{1}H$-$^{15}N$ BEST-TROSY of HMGB2 1-186 aa (black), HMGB2 ΔHMG-box1 (blue) and HMGB2 ΔHMG-box2 (purple). Sample concentration was 540 μM for HMGB2 1-186 aa and 100 μM for HMGB2 ΔHMG-box1 and ΔHMG-box2. Elution was done in a buffer containing 20 mM NaPi, 1 mM TCEP with 5% $D_2O$ at pH 6.7 and 298 K. A zoomed view is shown in b.

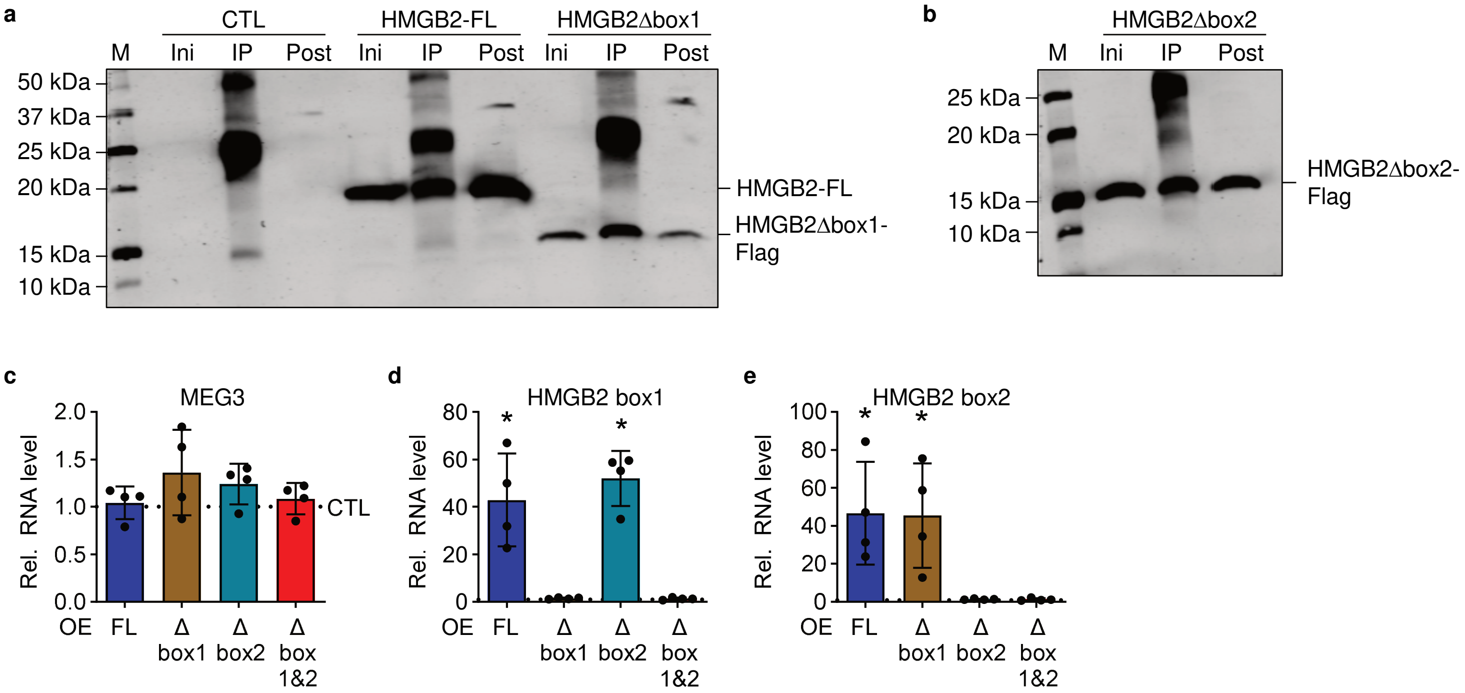


**Supplementary figure 6.**
**(a&b)** Immunoprecipitation (IP) with anti-Flag antibodies in HUVEC overexpressed with HMGB2-MYC-DDK full length (FL) or HMGB2Δbox1 (both shown in a) or HMGB2Δbox2 (shown in b). Samples were loaded onto a 15% glycine gel. 5% input (ini) is shown. M, Marker. **(c-e)** Relative RNA level of *MEG3* (c), *HMGB2 HMG-box1* (d) or *HMGB2 HMG-box2* (e) by RT-qPCR after overexpression (OE) of pcDNA3.1+-HMGB2 full length (FL), HMGB2 Δbox1, HMGB2 Δbox2 or HMGB2 Δbox1&2 in HUVEC for 24 h. An empty pcDNA3.1 served as negative CTL and was set as 1 (dashed line). n=4, paired t test. Error bars are defined as mean ± SD. $*p < 0.05$.
